# MPK3/MPK6-SOG1-RAD5A signalling module regulates DNA-crosslink repair in *Arabidopsis*

**DOI:** 10.64898/2026.12.09.772772

**Authors:** Gopal Banerjee, Sarvesh Jonwal, Pallavi Sharma, Alok Krishna Sinha

## Abstract

Plants are continuously exposed to genotoxic stress throughout their life cycle. *Suppressor of Gamma Response 1* (*SOG1*), a NAC domain transcription factor, has been identified as a plant-specific master regulator of DNA damage response (DDR) pathways. Under DNA damage conditions, the function of SOG1 is regulated by Ataxia-Telangiectasia Mutated 1 (ATM1)/Ataxia Telangiectasia and Rad3-Related 1 (ATR1) mediated phosphorylation. In this article, we have identified another phosphorylation-mediated regulatory pathway for SOG1 by MPK3 and MPK6 under DNA-crosslink (DNA-CL) conditions. Higher transcript abundance of *MPK3* and *MPK6* was observed upon treatment with DNA-damaging agents, including Mitomycin C (MMC) and Cisplatin (CisP). Simultaneously, hypersensitivity towards DNA-CL was also observed in *MPK3* and *MPK6* mutant lines. It was further observed that MPK3/6 regulate the expression of crucial DNA damage repair genes like *FAN1*, *RAD5A*, *MUS81* and *HRQ1* in a SOG1-dependent and independent manner. Later, it was confirmed that SOG1 physically binds the *RAD5A* promoter to regulate its expression, which is essential for withstanding DNA-CL. It has also been observed that SOG1, in a positive feedback loop, can regulate *MPK3* expression by directly binding its promoter.

**Summary statement:** This study identifies a previously unrecognized MPK3/MPK6-SOG1-RAD5A signalling module that integrates MAP kinase signalling with the plant DNA damage response during DNA crosslink repair. The findings illustrate a positive regulatory feedback loop between MPK3 and SOG1, providing new mechanistic insights into how plants maintain genome stability under genotoxic stress.

## Introduction

DNA crosslinks are covalent lesions that form between bases on the same DNA strand (intrastrand crosslinks) or between complementary strands (interstrand crosslinks). These lesions can block replication and transcription, leading to mutations or cell death if left unrepaired (Deans and West, 2011; Clauson et al., 2013). To withstand such a situation, plants possess a robust DNA damage response (DDR) network which integrates DNA damage perception, signal transduction, transcriptional reprogramming and DNA repair (Hu et al., 2016; Yoshiyama et al., 2014).

To date, many genes with diverse functions have been identified that orchestrate the DNA damage repair mechanism. One such is the Fanconi anemia (FA) pathway core proteins (FAC) and their associated proteins. This pathway is the major regulator in DNA-CL repair in animals and plants. Mutations in *FANCONI*/*FANCD2 ASSOCIATED NUCLEASE I* (*FAN1*) show strong sensitivity towards DNA-CL in *Arabidopsis* (Herrmann et al., 2015). Unlike FA pathway genes, which function during DNA replication, *Arabidopsis* also has a conserved RAD5 homolog, RAD5A, that functions in Post-Replication Repair (PRR) (Mannuss et al., 2010). Similar to *fan1* mutation, *rad5a* mutant also shows strong sensitivity towards DNA-CL (Kobbe et al., 2016). There are a few other genes that have been identified in *Arabidopsis* on the basis of homology search, like *MUS81* and *HRQ1,* which are also involved in DNA-CL repair (Enderle, et al., 2019 a; Herrmann et al., 2015; Mannuss et al., 2010; Röhrig et al., 2018). Though functionally these genes are highly conserved between plants and animals, transcriptional and post-translational regulation of these genes in plants remains poorly understood.

*SOG1*, a plant-specific NAC-domain transcription factor, functions as the central regulator of the DDR pathway (Bao et al., 2025). SOG1 controls the expression of a large array of genes involved in DNA damage repair, replication stress tolerance, cell cycle arrest, and programmed cell death (Ogita et al., 2018; Yoshiyama, 2016). SOG1 function is regulated primarily through phosphorylation by the ATM and ATR kinases, upon activation in response to DNA double-strand breaks and replication stress, respectively (Sjogren & Larsen, 2015; Yoshiyama et al., 2013; Yoshiyama et al., 2017). While this ATM/ATR-SOG1 axis represents the core DDR pathway in plants, recent studies suggest that SOG1 function might be regulated by MAP Kinases, under DNA cross-linking conditions (Hu et al., 2015). Whether MAP Kinases directly regulate SOG1 and its downstream transcriptional regulation during DNA cross-linking stress remains unexplored.

Mitogen-Activated Protein Kinases (MAPKs) are a group of evolutionarily conserved signalling regulators that function in a cascade. The cascade primarily consists of three subgroups of kinases: MAP Kinase Kinase Kinase (MAPKKK/MEKK), MAP Kinase Kinase (MAPKK/MEK), and MAPK (Banerjee et al., 2020). Together, they transduce a wide range of environmental and physiological cues into appropriate cellular responses (Sinha et al. 2011; Manna et al., 2023). MPK3 and MPK6, the two most studied members of MAPK family, are known to be activated in response to exposure of heavy metals like Cd and As, which are toxic to plants (Bhatia et al., 2026; Yeh et al., 2004; Yeh et al., 2007). Previous studies have also identified the roles of these two MAP Kinases in UV-B perception and signalling in both *Arabidopsis* and rice (Banerjee et al., 2023). Although low UV-B exposure acts as a developmental signal, high UV-B exposure can induce DNA crosslinking and ROS generation, ultimately leading to cell death (Ichimura et al., 2000; Jammes et al., 2009). In addition to plants, treatment with anti-cancer drugs like CisP (Cisplatin) activates MAP Kinase in animal cell lines(Brozovic & Osmak, 2007). Despite the proven role of MAP kinase in genotoxic conditions, the exact role of MAP Kinase in the DNA damage response remains to be explored.

Here, we used MMC (Mitomycin C) and CisP, which preferentially induce interstrand and intrastrand DNA crosslinks, respectively, to investigate MAPK-mediated DNA damage responses in Arabidopsis (Sakamoto et al., 2025). Using genetic, biochemical, and molecular approaches, we have evaluated the transcriptional and post-translational regulation of MPK3 and MPK6 in response to MMC and CisP. We have also examined the potential interactions and phosphorylation of SOG1 by MPK3 and MPK6. The downstream transcriptional regulation of some DNA-CL repair pathway genes, such as *RAD5A*, *FAN1*, and *MUS81*, by the MPK3/6-SOG1 regulatory axis has also been evaluated in this study.

## Results

### MPK3 and MPK6 are involved in the DNA-CL repair pathway

Initially, the involvement of *MPK3* and *MPK6* in the plant DNA-CL repair pathway was assessed by examining their expression in Col-0 seedlings upon exposure to MMC and CisP. *MPK3* transcript abundance showed a steady three to four-fold induction, in both treatment condition relative to untreated controls (Fig. 1a, b). *MPK6* expression showed near two fold increase only after 4h of MMC treatment, whereas CisP treatment induced an approximately four-fold increase after 8h (Fig. 1a, b). We next examined MAPK activation using an anti-pTEpY antibody, which detects MAPKs phosphorylated at the conserved TEY motif by upstream MAPK Kinases (MAPKKs/MEKs) (Verma et al., 2021). Western blot analysis revealed phosphorylation of proteins in the 40-45 kDa range following MMC and CisP treatment. These signals may correspond to MPK3 and MPK6 (Fig. 1c). Immunoblotting with anti-AtMPK3 and anti-AtMPK6 antibodies further revealed a significant increase only in MPK3 protein abundance upon MMC treatment, while CisP treatment significantly increased the abundance of both MPK3 and MPK6 (Fig. 1c). Actin was used as a loading control. We next examined MAPK activation in the mutant background following genotoxin treatments. Even in the absence of DNA-damaging agents, MPK6 activation was higher in the *mpk3-1* background, whereas MPK3 activation was higher in the *mpk6-2 background,* compared to Col-0. Following MMC and CisP treatments, the activation levels of MPK3 in *mpk6-2* and MPK6 in *mpk3-1* were even higher than their respective controls. This comparative analysis also indicated that the activated MAP Kinase signals detected in Col-0 corresponded to MPK3 and MPK6 (Fig. 1d). In line with increased activation, MPK6 protein abundance in *mpk3-1* and MPK3 protein abundance in *mpk6-2* was higher, upon MMC and CisP treatments to that of Col-0 (Fig. 1d). This observation indicates that both genes are involved in the DNA-CL repair pathway and try to function in redundancy.

**Figure 1.**
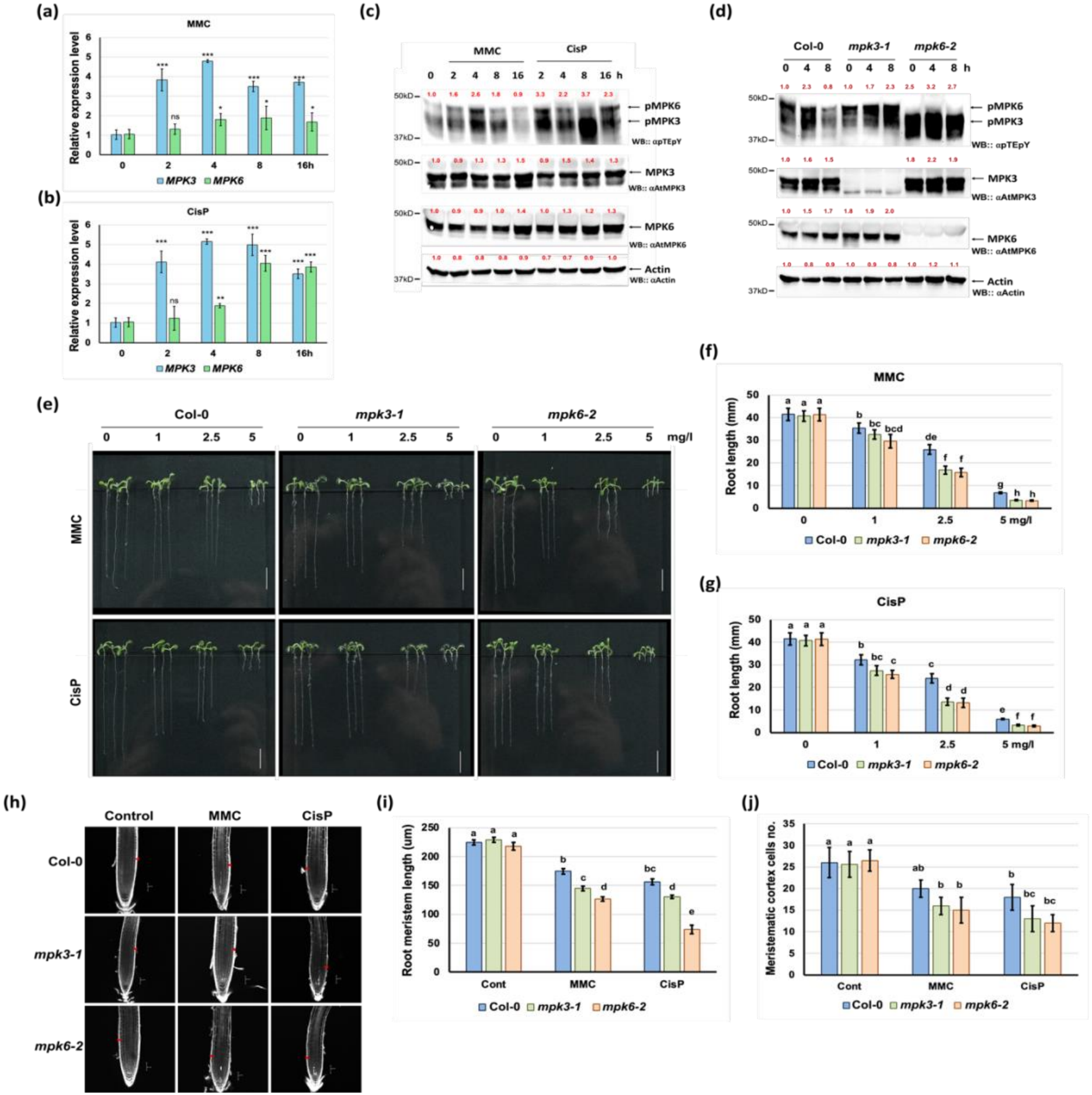
MPK3 and MPK6 are involved in plant DNA-CL repair. **(a & b).** Expression analysis of MPK3 and MPK6 after MMC (a) and CisP (b) treatment at different time points. **(c).** Analysis of MPK3 and MPK6 protein levels and identification of active MAP Kinase levels upon MMC and CisP treatment at different time points. Actin was used as a control for protein level and calculated band intensity is normalized to that of actin. **(d).** Detection of protein level and phosphorylated MAP Kinase level in Col-0, *mpk3-1*, and *mpk6-2* mutant backgrounds after 0, 4 and 8 h of CisP treatment. The actin protein level, detected with an anti-Actin antibody, was used as a control calculated band intensity is normalized to that of actin. **(e).** Image of representative seedlings of Col-0, *mpk3-1*, and *mpk6-2* after ten days of MMC and CisP treatment at different concentrations. White standard bar indicates 10mm. (**f & g).** Root length analysis of MMC (f) and CisP (g) treated seedlings (n∼30). **(h).** Propidium iodide-stained images of Col-0, *mpk3-1*, and *mpk6-2* roots as captured under a confocal microscope. Seedlings were treated with 2.5 mg/l of MMC or CisP for ten days on solid medium. (**i & j).** Meristem length (I) and cortical cell number (J) of 2.5mg/l MMC and CisP-treated Col-0, *mpk3-1* and *mpk6-2* root tips (n∼20). P Value ≤ 0.001 ‘***’, ≤ 0.01 ‘**’, ≤ 0.05 ‘*’. Different letters represent significant changes observed in Tukey’s multiple comparisons test.

The *mpk3* and *mpk6* mutant lines were further examined for their sensitivity to MMC and CisP (Fig. 1e). Compared to Col-0, both *mpk3-1* and *mpk6-2* show a significant reduction in root growth following treatment with either DNA-damaging agent (Fig. 1f, g). Confocal analysis of the root meristem region, following 10day 2.5 mg/l MMC or CisP treatment, further revealed increased cell death rates, reduced meristem length and cortical cell number in both mutant lines compared to Col-0 (Fig. 1h-j). Together, these findings indicate that loss of either *MPK3* or *MPK6* is associated with increased sensitivity to DNA crosslinking agents, and both kinases contribute to the plant response to DNA damage.

To evaluate the reason for the higher sensitivity of *mpk3-1* and *mpk6-2* towards DNA-CL, expression of *SOG1,* along with some DNA-CL repair genes, was studied in the Col-0, *mpk3-1,* and *mpk6-2* seedlings. Interestingly, under untreated conditions, the expression of *SOG1, FAN1, RAD5A, MUS81, and HRQ1* was significantly higher in *mpk3-1* and *mpk6-2* lines compared to Col-0 (Fig. S1a). However, following MMC and CisP treatments, relative induction of *SOG1* expression was significantly lower in both the mutant backgrounds to that of Col-0 (Fig. S1b). A similar pattern was observed for the DNA-CL repair genes examined (*RAD5A*, *FAN1*, *MUS81*, and *HRQ1*), whose treatment-induced expression was significantly lower in MMC- and CisP-treated *mpk3-1* and *mpk6-2* seedlings than Col-0 (Fig. S1c). These findings indicate MPK3 and MPK6 contribute to the regulation of the expression of DNA-CL repair genes through a previously unexplored module.

Expression of the DNA-CL repair pathway genes in *the sog1* mutant was also studied (Fig. S2). Under untreated conditions, the expression of the genes examined did not differ significantly between *sog1-1* and Col-0. Following MMC and CisP treatments, *MUS81* and *HRQ1* showed similar induction patterns in Col-0 and *sog1-1* seedlings. In contrast, the expression of *FAN1* and *RAD5A* was significantly lower in *sog1-1* than in Col-0 following both treatments (Fig. S2). These findings suggest that SOG1 contributes to the DNA damage-induced expression of *FAN1* and *RAD5A,* whereas the induction of *MUS81* and *HRQ1* appears to be less dependent on SOG1.

### SOG1 is a phosphorylation target of MPK3 and MPK6

Based on our previous findings, we hypothesized that MPK3 and MPK6 might regulate the expression of DDR pathway genes by phosphorylation-mediated regulation of SOG1. To test this hypothesis, we first investigated the possibility of SOG1 interacting with MPK3 and MPK6 using yeast two-hybrid (Y2H) and bimolecular fluorescence complementation (BiFC) assays.

For the Y2H assay, MPK3 and MPK6 were cloned in-frame with the GAL4 activation domain (AD), and SOG1 was cloned with the GAL4 binding domain (BD). SOG1-BD exhibited a strong auto-activation when co-transformed with empty-AD vector. Apparently, serial dilution assays showed robust growth of yeast co-expressing SOG1-BD with either MPK3-AD or MPK6-AD along with the empty AD vector in SD-A/H/L/W dropout medium. To suppress SOG1-BD autoactivation, the assay was repeated using SD-A/H/L/W medium supplemented with 65mM 3-AT. Under this condition, growth was observed only in the MPK3-AD/SOG1-BD and MPK6-AD/SOG1-BD combinations, as well as the positive control, suggesting positive interaction between SOG1 and MPK3 and MPK6. Similar results were obtained when the vectors were swapped, i.e., *MPK3* and *MPK6* were cloned with the BD domain, and *SOG1* was cloned with the AD domain (Fig. 2a). We further examined these interactions using the BiFC assay. SOG1 was fused with nYFP while MPK3 and MPK6 were fused with cYFP. Reconstituted YFP fluorescence was observed only when SOG1 was co-infiltrated with either MPK3 or MPK6 (Fig. 2b). Together, these findings confirm that SOG1 physically interacts with MPK3 and MPK6.

**Figure 2.**
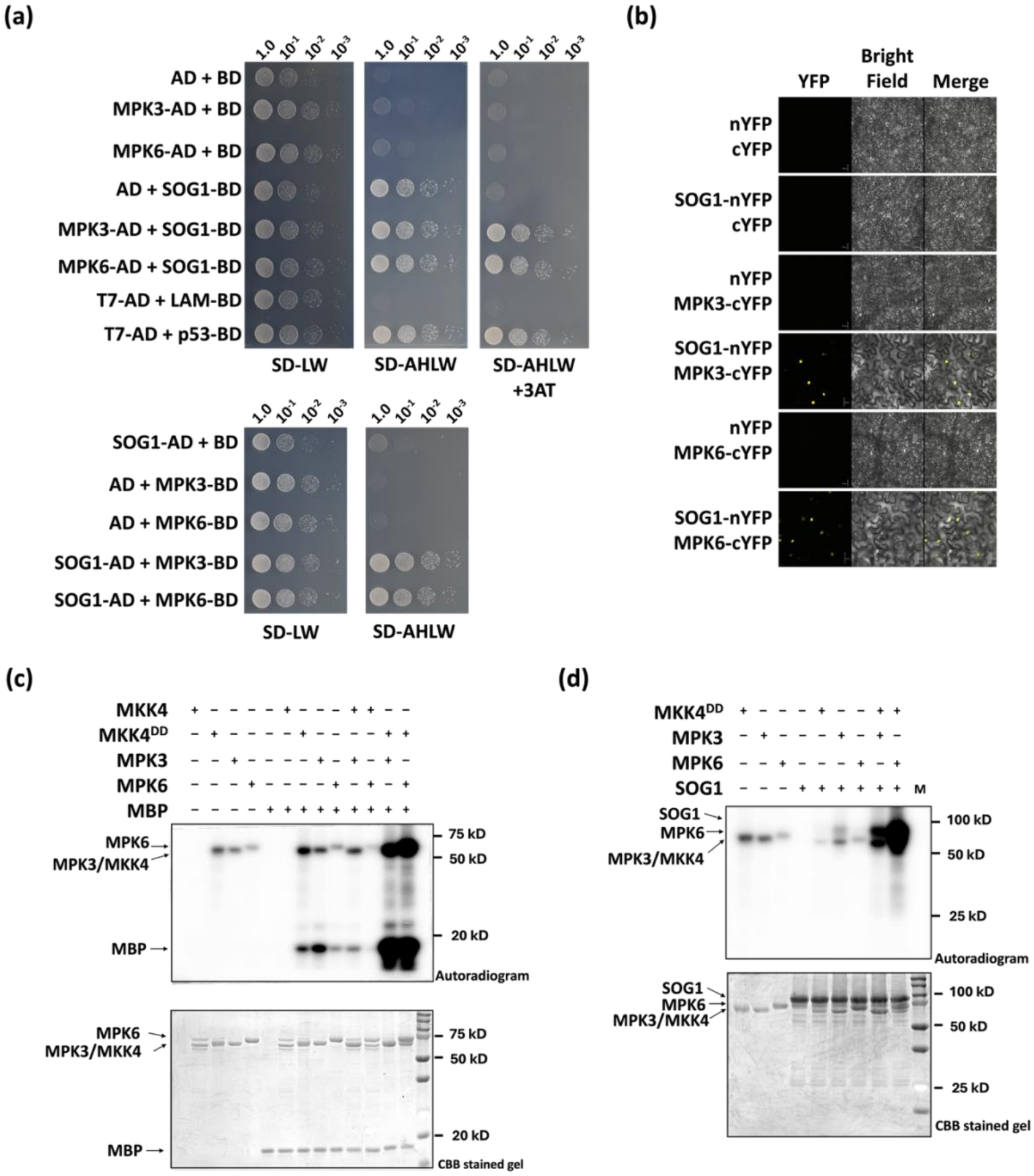
MPK3 and MPK6 physically interact and phosphorylate SOG1. **(a).** Yeast two-hybrid interaction assay of SOG1 with MPK3 and MPK6. T7, Lam, and p53, in combination, were used as positive and negative controls. **(b).** BiFC assay of SOG1 with MPK3 and MPK6 showing SOG1 interacts with MPK3 and MPK6 in planta. **(c).** *In vitro* kinase assay using MPK3, MPK6, MKK4 and MKK4^DD^ as kinases and MBP as substrate. Results indicate that bacterially expressed and purified MPK3 and MPK6 exhibit very low levels of autophosphorylation and transphosphorylation. The intensity of MPK3 and MPK6 auto-phosphorylation and transphosphorylation increases when MKK4^DD^ phosphorylates them. It was also observed that MKK4 cannot phosphorylate and activate MAP kinases. **(d).** *In vitro* kinase assay showing SOG1 gets phosphorylated by MPK3 and MPK6. MKK4^DD^ was used as an upstream MEK to activate MPK3 and MPK6.

Next, to decipher whether this interaction also leads to SOG1 phosphorylation, an *in vitro* kinase assay was performed. For the *in vitro* kinase assay, GST-tagged recombinant proteins were used. Bacterially expressed, purified MPK3 and MPK6 showed very low autoactivation and transphosphorylation as detected using MBP as a substrate. To activate MPK3 and MPK6, a previously known upstream MAPKK, MKK4, was initially used (Shao et al., 2020). As MKK4 did not show any transphosphorylation on MBP, MPK3 and MPK6, a constitutively active version, MKK4^DD^, was later used to phosphorylate and activate MPK3 and MPK6 (Fig. 2c) (Shao et al., 2020). Further to rule out the possibility of GST being a substrate of MPK3 and MPK6, GST was tested for phosphorylation in an *in vitro* kinase assay. No phosphorylation of GST by MKK4DD, MPK3 and MPK6 alone or in combination was observed in autoradiogram image (Fig. S3a). An *in vitro* kinase assay using SOG1 as substrate demonstrated that MPK3 and MPK6 can phosphorylate SOG1. The level of SOG1 phosphorylation increased drastically when MKK4^DD^ was used to activate MPK3 and MPK6 (Fig. 2d & Fig. S3b). It was also confirmed that the increase in SOG1 phosphorylation is not due to direct phosphorylation by MKK4^DD^, as only MKK4^DD^ auto-phosphorylation was observed, but no SOG1 phosphorylation was detected when incubated with MKK4^DD^ alone. Together, these findings indicate that both MPK3 and MPK6 phosphorylate SOG1.

### *MPK3* and *MPK6* function upstream of *SOG1*

To investigate the genetic relationship between *MPK3*, *MPK6* and *SOG1*, in response to DNA crosslinking, we generated the *mpk3-1 sog1-1* and *mpk6-2 sog1-1* double mutants. Neither double mutant exhibited any obvious growth abnormalities during vegetative or reproductive development (Fig. S4). We next examined the sensitivity of these mutants to MMC and CisP by assessing root growth. At higher concentrations (2.5 or 5 mg/l), all mutant lines exhibited similar hypersensitivity in root growth compared with Col-0 following treatment with either agent (Fig. 3a, b). However, at the lower concentration (1mg/l), differences in sensitivity were evident. The *mpk3-1 and mpk3-1 sog1-1* lines showed the least reduction in root elongation, whereas *sog1-1* and *mpk6-2 sog1-1* showed the greatest reduction. The *mpk6-2* exhibited an intermediate sensitivity in root elongation (Fig. 3a, b). Furthermore, confocal imaging of the root apical region following treatment with 2.5mg/l MMC and CisP revealed increased cell death and a reduced meristematic zone in all mutant lines compared to Col-0 (Fig. 3c-e).

**Figure 3.**
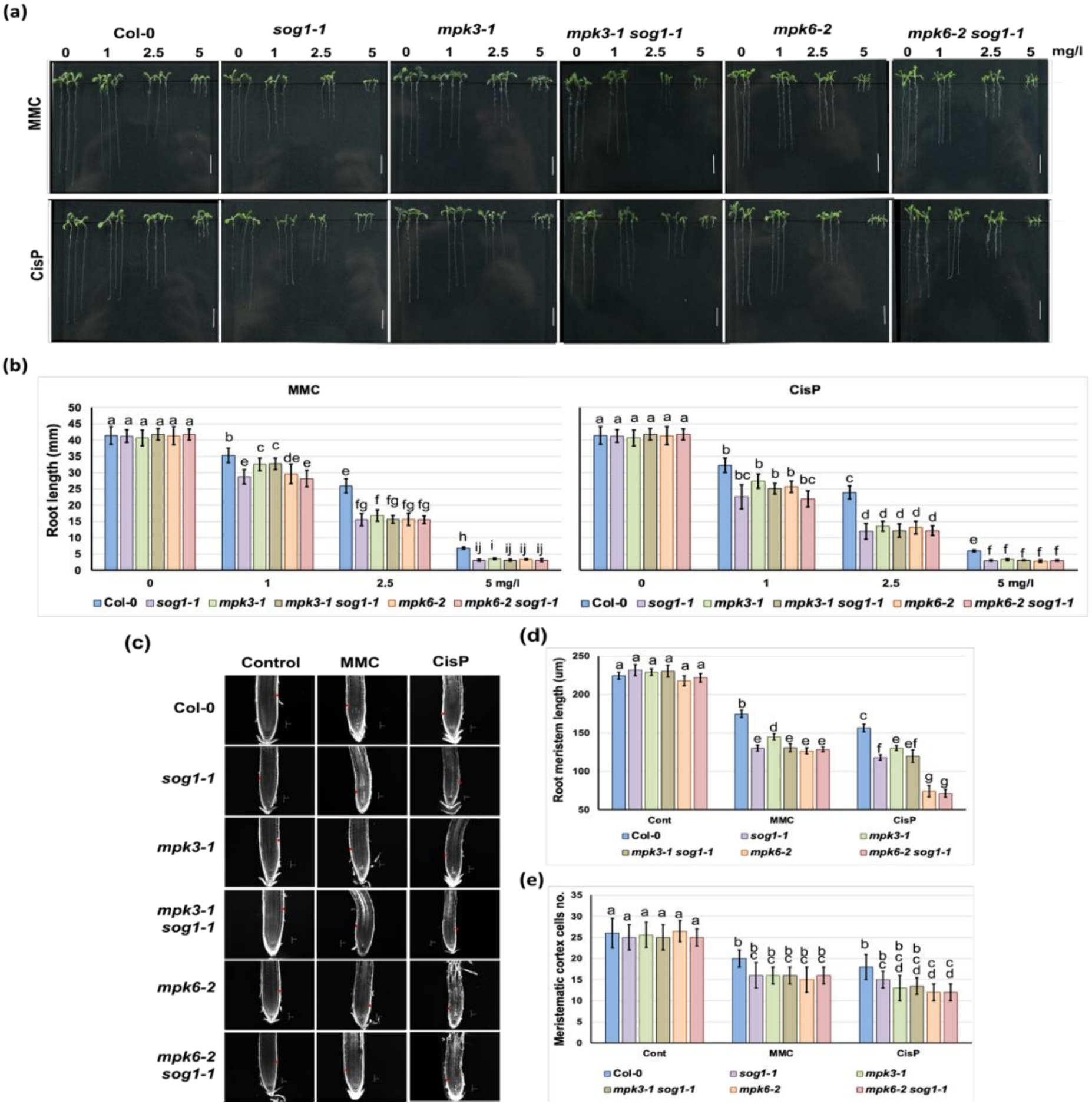
MPK3/6-SOG1 function in a linear pathway regulating DNA-CL repair. **(a).** Image of representative seedlings of Col-0, *sog1-1*, *mpk3-1*, *mpk3-1 sog1-1, mpk6-2 and mpk6-2 sog1-1* after ten days of MMC and CisP treatment at different concentrations. White standard bar indicates 10mm. **(b).** Root length analysis of ten-day-old MMC- and CisP-treated seedlings (n∼30). **(c).** Propidium iodide-stained images of Col-0, *sog1-1*, *mpk3-1*, *mpk3-1 sog1-1, mpk6-2 and mpk6-2 sog1-1* roots as captured under a confocal microscope. Seedlings were treated with 2.5 mg/l of MMC or CisP for 10 days post-germination on solid media. **(d & e).** Meristem length (d) and cortical cell number (e) of 2.5mg/l MMC and CisP-treated Col-0, *mpk3-1*, *mpk6-2*, *sog1-1* and double mutant root tips (n∼20). Different alphabets represent significant changes observed in Tukey’s multiple comparisons test.

We next examined the expression of *FAN1*, *RAD5A*, *MUS81*, and *HRQ1* in the double mutants and compared them with those of the corresponding single mutants and Col-0. Under both MMC and CisP treatments, *FAN1* and *RAD5A* showed lower relative expression in all mutant backgrounds across different time points to that of Col-0, with comparable transcript levels among mutant lines (Fig. 4a, b). The expression pattern of *MUS81* differed between the two treatments. Following MMC treatment, *MUS81* expression increased by approximately two- to three-fold in the mutant seedlings, compared with an approximately five-fold increase in Col-0. In contrast, following CisP treatment, *MUS81* expression in *sog1-1* showed a level similar to that in Col-0, increasing approximately three-fold to four-fold after 4 h and four-fold to five-fold after 8 h of treatment. Notably, the relative expression levels of *MUS81* in *mpk3-1 sog1-1* and *mpk6-2 sog1-1* was comparable to those of *mpk3-1* and *mpk6-2,* respectively, at different time points following CisP treatment (Fig. 4c). For *HRQ1*, relative expression was higher in *sog1-1* than Col-0 at different time points following both MMC and CisP treatments (Fig. 4d). In contrast, *HRQ1* expression levels overlapped among *mpk3-1*, *mpk6-2, mpk3-1 sog1-1* and *mpk6-2 sog1-1* seedling and were lower than those observed in Col-0 and *sog1-1* (Fig. 4d). This data indicates *MPK3* and *MPK6* regulate the expression of *FAN1* and *RAD5A* probably via *SOG1*. The expression of *HRQ1* and *MUS81* is also regulated by *MPK3* and *MPK6* through a mechanism independent of SOG1.

**Figure 4.**
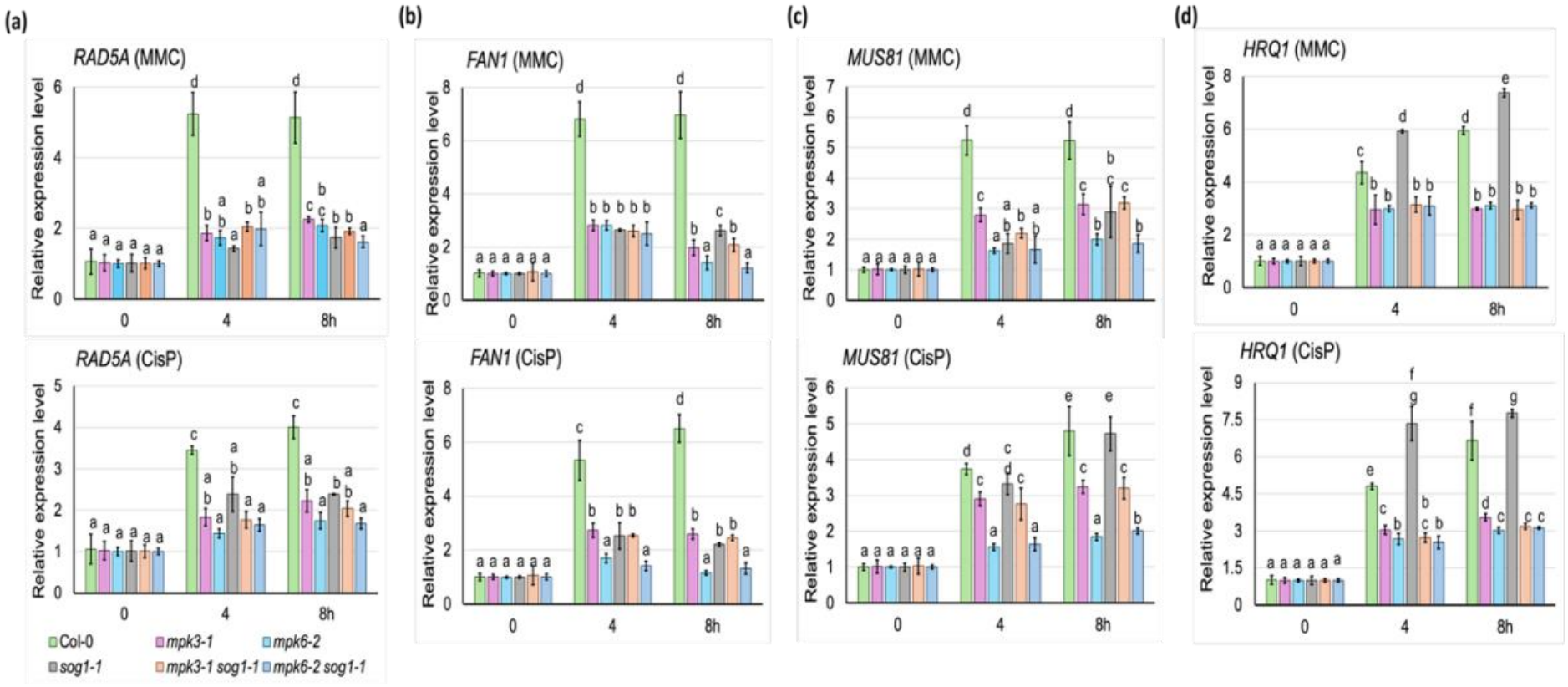
Expression analysis of DNA-CL repair genes. Relative expression of *RAD5A* (a), *FAN1* (b), *MUS81* (c) and *HRQ1* (d) in Col-0, *sog1-1*, *mpk3-1*, *mpk3-1 sog1-1, mpk6-2 and mpk6-2 sog1-1* background after 2.5mg/l MMC and CisP treatment for 4 or 8h. *FAN1* and *RAD5A* showed similar expression patterns in all the mutant lines, unlike *MUS81* and *HRQ1*, indicating that MPK3 and MPK6 regulate the DNA damage response pathway via multiple nodes. Different letters represent significant changes observed in Tukey’s multiple comparisons test.

### SOG1 promotes the expression of *RAD5A* by directly binding to its promoter

As lower expression levels of *RAD5A* and *FAN1* in both MMC and CisP treatments were consistent across all mutant lines, we screened the promoters of these genes for SOG1-binding elements (CTT[N7]AAG) (Ogita et al., 2018). Interestingly, a putative SOG1-binding site was identified in the cis-regulatory regions of both genes (Fig. 5a, Fig. S5a, b). We selected *RAD5A* to experimentally validate SOG1 binding to its promoter. *In silico* analysis using the top-ranked docking model revealed a stable complex in which SOG1 engages both strands of the DNA duplex (Fig. S6). Interface analysis identified multiple protein residues that contribute to DNA binding, forming a continuous interaction surface. The major DNA-contacting regions were located in the N-terminal region (Pro56-Asp68) and a distal C-terminal region (Trp345-Leu429) (Fig. S6).

**Figure 5.**
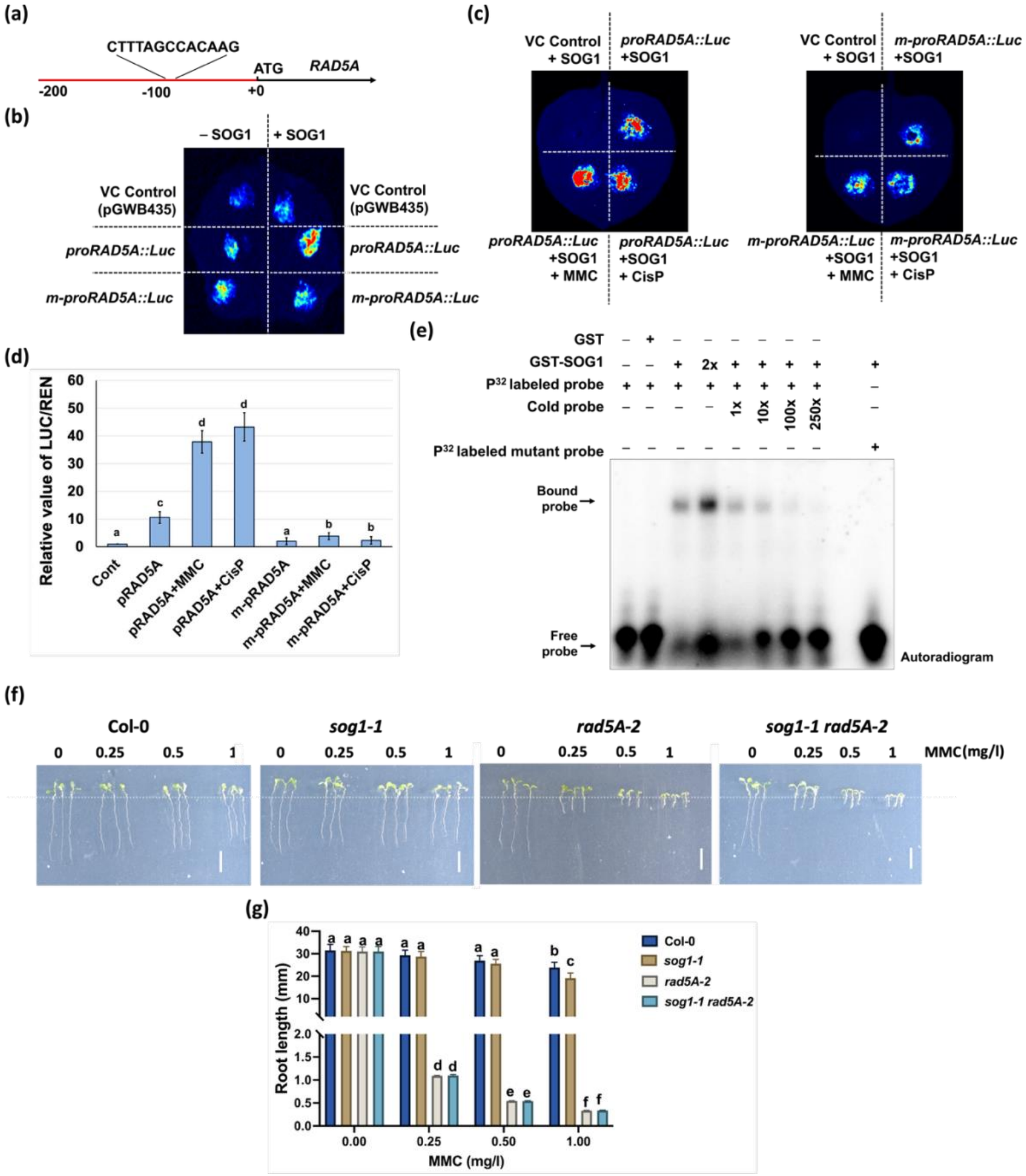
SOG1 directly binds to the *RAD5A* promoter. **(a).** Putative SOG1 binding region in the *RAD5A* promoter. **(b).** In planta validation of SOG1 binding to the *RAD5A* promoter using a reporter assay. Luciferase activity was observed when *proRAD5A::Luc* was infiltrated with SOG1.No signal was observed when *(m)-pRAD5A::Luc* construct was used. Images were captured after application of Luciferin at the site of infiltration. (**c**). *RAD5A* promoter activity by SOG1 under DNA-CL condition. MMC and CisP were applied to the infiltrated region of the leaf four hours before visualization. Very strong luciferase activity was detected when the DNA-damage agent was applied in combination with *RAD5A::Luc* and SOG1. **(d).** Comparative representation of dual luciferase assay showing very high Luciferase activity under the *RAD5A* promoter in the presence of genotoxin. Significant but low activity was also detected when only the *RAD5A::Luc* with SOG1 combination was quantified. No significant activity was detected in the mutant *RAD5A* promoter. **(e).** EMSA assay showing SOG1 binding to the *RAD5A* promoter region, as observed in the autoradiogram image. The binding was abolished when either empty GST or a mutated promoter region was used in combination with SOG1. A gradual reduction in the radio-labelled probe was also observed as the cold probe concentration increased. **(f).** Image of representative seedlings of Col-0, *sog1-1*, *rad5A-2 and sog1-1 rad5A-2* after seven days of MMC treatment at different concentrations. White standard bar indicates 10mm. **(g).** Root length of MMC -treated seedlings after seven days (n∼30). Different letters represent significant changes observed in Tukey’s multiple comparisons test.

Furthermore, to confirm this *in planta*, a promoter-reporter assay was performed. A 400bp region of *the RAD5A* promoter, extending upstream from the translation start site, was cloned into pGWB435 to generate *pRAD5A::Luc* reporter construct. The promoter region was restricted to 400bp to avoid including the coding region of an adjacent gene, which could otherwise complicate the interpretation of reporter activity. Simultaneously, the CDS region of SOG1 was cloned under the control of the CaMV 35S promoter to enable its expression in plant cells. Co-infiltration of the *pRAD5A::Luc* reporter and the 35S::*SOG1* resulted in strong luciferase activity, whereas infiltration of the reporter construct alone produced only a faint signal (Fig. 5b). For further confirmation, the SOG1-binding site (CTT[N7]AAG) in the *RAD5A* promoter was mutated to AAA[N7]TTT, generating the *m-ProRAD5A* reporter construct. Co-infiltration of this *mutated* reporter with the 35S::*SOG1* resulted in negligible luciferase activity (Fig. 5b). These findings strengthen our hypothesis that SOG1 binds to the promoter of *RAD5A*.

We next examined the effect of DNA-CL on this interaction; the (*ProRAD5A::Luc* and 35S::*SOG1*) infiltrated regions were treated with MMC and CisP four hours before imaging. Both treatments resulted in stronger luminescence than in the untreated condition (Fig. 5c). In contrast, no apparent increase in luminescence was observed following MMC or CisP treatment when the mutated *m-proRAD5::Luc* construct was used (Fig. 5c).

Finally, a dual-luciferase assay was employed to quantify the interaction efficiency under different conditions. For this experiment, *proRAD5A or m-proRAD5A* was cloned upstream of the firefly luciferase *(LUC*) reporter gene, while 35S::*REN* served as an internal control. The highest relative luciferase activity was observed when the *proRAD5A::LUC* reporter was co-expressed with SOG1 following MMC and CisP treatment, followed by the untreated *proRAD5A::LUC* + SOG1 combination (Fig. 5d). In contrast, the mutated *m-proRAD5A::LUC* reporter exhibited negligible activity, even following MMC or CisP treatment (Fig. 5d).

To determine whether SOG1 directly binds to the *RAD5A* promoter, we performed an electrophoretic mobility shift assay (EMSA). A 120 bp, P^32^-labelled, promoter fragment containing the putative SOG1-binding motif along with about 50bp flanking region at each side was used for SOG1 binding. GST-SOG1 was used for the assay, and GST was used as a control. Incubation of the P^32^-labelled probe with recombinant GST-SOG1 resulted in a mobility shift (Fig. 5e). Addition of increasing concentrations of unlabeled competitor probe progressively reduced the intensity of the shifted band. No mobility shift was observed with GST and when the mutated *RAD5A* promoter with SOG1 was used (Fig. 5e). Together, these findings demonstrate that SOG1 directly binds to the *RAD5A* promoter in vitro and also support its role in regulating *RAD5A* promoter activity in planta.

To validate these findings in the context of DNA-CL repair, a double mutant of *sog1-1 rad5A-2* was generated by crossing *sog1-1* with *rad5A-2*. The generated mutant lines showed no growth abnormalities during either vegetative or reproductive development (Fig. S7a). We next examined their sensitivity to MMC. Both *rad5A-2* and *sog1-1 rad5A-2* exhibited comparable hypersensitivity to all the tested concentrations of MMC (Fig. 5f, g & Fig. S7b). The absence of an enhanced sensitivity phenotype in the double mutant relative to *rad5a-2*, together with the evidence from promoter-binding and reporter assays, supports the possibility that *SOG1* and *RAD5A* function in the same genetic pathway, with SOG1 acting upstream of *RAD5A* for regulating DNA CL repair.

### SOG1 and MPK3 function in a feedback loop

Feedback regulation of MAP Kinase expression by their target transcription factors has previously been reported (Singh & Sinha, 2016). So, we also examined this possibility by initially studying the expression of *MPK3* and *MPK6* in the *sog1-1* background and comparing it with that in Col-0 under MMC and CisP treatments. Interestingly, *MPK3* expression was significantly lower in *sog1-1* compared to Col-0 following both treatments. In contrast, MPK6 expression was significantly higher in the *sog1-1* background under the same conditions (Fig. 6a, b). We next examined MPK3 and MPK6 protein abundance and MAPK activation on *sog1-1* and Col-0 seedlings under DNA-CL conditions. Notably, increased MAPK activation was detected in *the sog1-1* background, even in the absence of DNA-damaging agents (Fig. S8). Analysis of protein abundance further revealed no detectable change in MPK3 protein in *the sog1-1* seedlings following DNA-CL treatment. In contrast, MPK6 protein abundance increased markedly with increasing duration of CisP treatment in the *sog1-1* background (Fig. S8).

**Figure 6.**
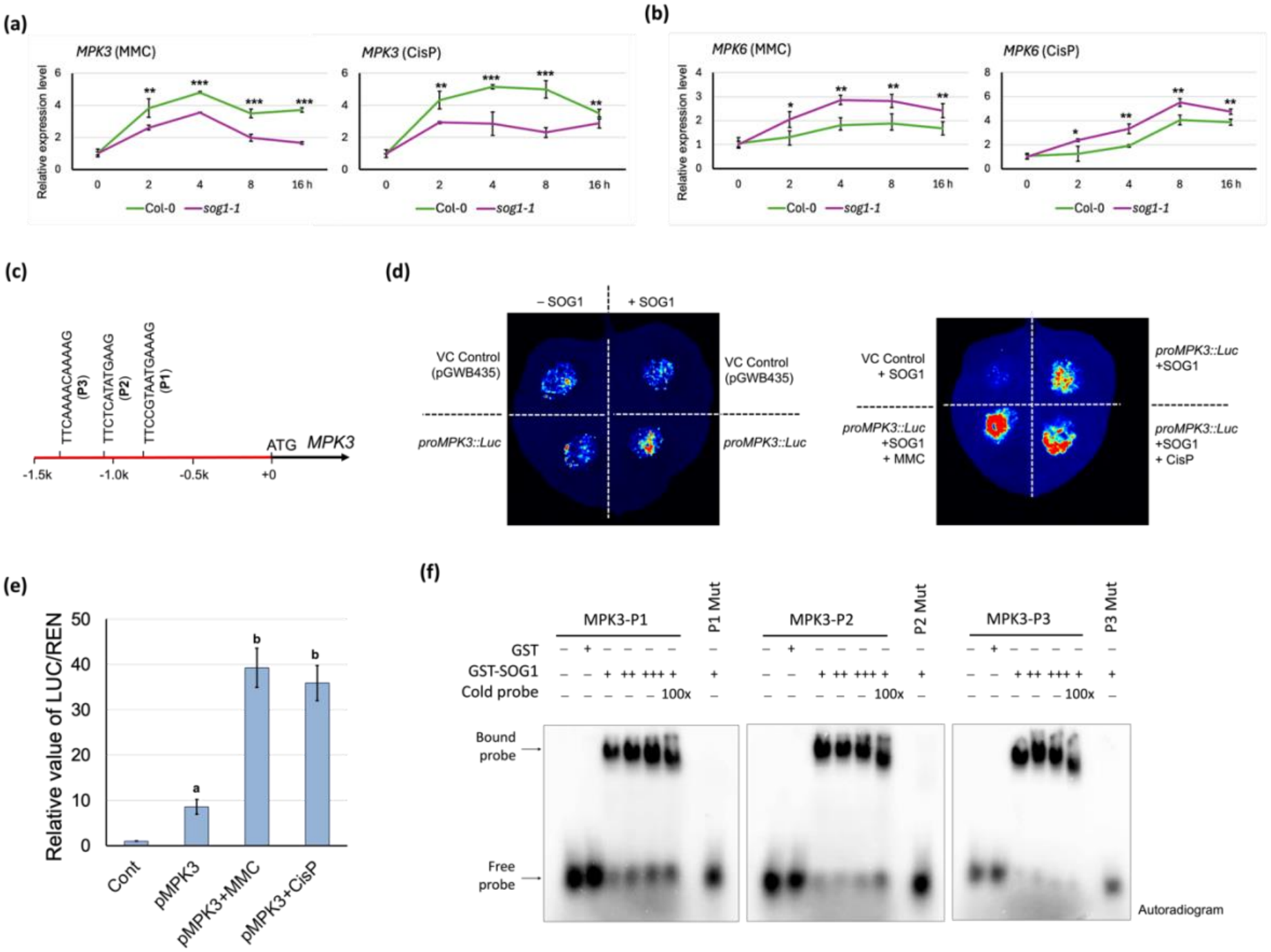
SOG1 binds to the MPK3 promoter and regulates its expression in a feedback loop. **(a & b).** Comparative expression analysis of MPK3 and MPK6 in Col-0 and *sog1-1* backgrounds upon MMC and CisP treatment. **(c).** Putative SOG1 binding sites in the *MPK3* promoter. **(d).** Promoter activity assay using Luciferase as a reporter, with or without MMC and CisP, demonstrating SOG1 binding to the *MPK3* promoter *in planta* under DNA-CL conditions. **(e).** Comparative representation of dual luciferase assay showing SOG1 binding in the MPK3 promoter. The efficiency of SOG1 binding significantly increases under DNA-damage conditions. **(f).** EMSA assay depicting SOG1 binding to all three identified sites in the MPK3 promoter. A shift in DNA containing the SOG1 binding site was observed in all three autoradiogram images. Initially, an increase in bound probe was observed as protein concentration increased. A significant decrease in bound probe level was also observed when 100X cold probe was used. P Value ≤ 0.001 ‘***’, ≤ 0.01 ‘**’, ≤ 0.05 ‘*’. Different letters represent significant changes observed in Tukey’s multiple comparisons test.

To investigate whether SOG1 directly regulates the expression of *MPK3* and *MPK6*, we screened the 2-kb promoter region of both genes for putative SOG1-binding motifs. Three putative SOG1-binding sites were identified in the *MPK3* promoter, whereas no such sites were detected in the MPK6 promoter (Fig. 6c, Fig. S9). We therefore selected the *MPK3* promoter for further analysis. A *pMPK3::LUC* promoter reporter construct was generated and co-infiltrated with SOG1. Co-expression of SOG1 resulted in higher luminescence than the control condition, indicating SOG1-dependent activation of the *MPK3* promoter (Fig. 6d). Furthermore, luminescence increased following treatment of 2.5mg/l MMC or CisP for four hours before imaging (Fig. 6d). A similar increase in promoter activity under these conditions was also observed in the dual luciferase assay (Fig. 6e).

To determine whether SOG1 could directly bind to the three predicted sites in the *MPK3* promoter, we performed EMSA using three separate P^32^-labelled DNA probes, each containing one of the predicted binding sites. A clear mobility shift was observed for all three probes in the presence of recombinant GST-SOG1 (Fig. 6f). No shift was detected when GST alone or when the corresponding mutated probes were incubated with GST-SOG1 (Fig. 6f). Furthermore, competition with increasing concentrations of unlabeled probes progressively reduced the intensity of shifted bands (Fig. 6f). These results demonstrated that SOG1 can bind directly to all three predicted sites in the MPK3 promoter *in vitro*. Together with the promoter reporter results, these findings support a role of SOG1 in activating MPK3 expression and suggest a potential feedback relationship between SOG1 and MPK3.

## Discussion

MAP Kinase signalling cascade is involved in regulating diverse plant stress responses (Shi et al., 2025). Considering that exposure to stress conditions like UV-B, ROS, and heavy metals, which directly threaten plant genome integrity, also activates MPK3 and MPK6, it becomes relevant to understand whether and how these two MAP Kinases are involved in maintaining plant genome integrity (Banerjee et al., 2023; Bhatia et al., 2026; Jalmi & Sinha, 2015). This study found that MPK3 and MPK6 are positively regulated not only at the transcriptional level but also at the post-translational level in response to MMC- and CisP-mediated DNA-CL damage. Interestingly, between the two treatment conditions, CisP showed more robust activation of MAP kinases than MMC. As CisP generates intra-strand crosslinks, this finding also indicates that MAP Kinases are more active in intra-strand crosslink repair compared to inter-strand crosslink repair (Röhrig et al., 2018). Inter-strand crosslinks are considered highly detrimental, as they can impair DNA replication and transcription. If not repaired properly, DNA-CL could also lead to DNA double-strand breaks and cell death (Enderle, et al., 2019 b). Studies with mammalian cell lines have also shown that CisP treatment induced DNA-CL damage and activated MAP Kinases (Brozovic & Osmak, 2007). Although the molecular framework underlying this activation remains poorly understood, it suggests a conserved role for MAP Kinases in regulating DNA-CL damage.

The hypersensitivity of both *mpk3-1* and *mpk6-2* towards MMC and CisP treatment, compared to Col-0, indicates that these two MAP kinases play a very important role in DNA-CL repair. Root length analysis also confirmed our previous observation that MPK3 and MPK6 are more important for intra-strand DNA-CL repair than for inter-strand DNA-CL repair. This is because both mutant lines showed greater sensitivity to CisP than to MMC under low or moderate genotoxic stress (1 or 2.5 mg/L). Previous studies with MPK3 and MPK6 have indicated that these two MAP kinases also regulate cell division; MPK6 in particular regulates cell division in the root apical meristem. Considering altered cell division, in *MPK3* or *MPK6* mutant or DNA damage, could affect meristem size, meristem length or cell number was checked in the mutant lines. Though there was no significant change in meristem architecture as reported previously, both MMC and CisP significantly affected the *mpk3-1* and *mpk6-2* meristem regions compared to Col-0 (Shao et al., 2020). Together with the reduced meristem size and higher cell death frequency in *mpk3-1* and *mpk6-2, this* indicates that MPK3 and MPK6 maintain cell division rate and cell viability under DNA-CL condition

Interestingly, it was also observed that mutation of MPK3 and MPK6 can activate genes such as helicases (*RAD5A and HRQ1)* and nucleases (*FAN1 and MUS81*), as well as *SOG1,* even under control conditions. Although the exact reason for this response is unclear, it may be due to inhibition of cell division. Recently, MPK3 and MPK6 have been reported to regulate the expression of genes involved in DNA replication via phosphorylating the E2F transcription factor (Singh et al., 2023). It was also observed that this phosphorylation is crucial; abolishing it inhibits DNA replication and halts the cell cycle at S phase (Singh et al., 2023). Interestingly, under DNA-CL conditions, the relative upregulation of these genes’ expression was not as high as in Col-0, suggesting a more direct regulation. Given that MAP Kinase is not known to function as a transcription factor, it is interesting to know how *MPK3* and *MPK6* regulate the expression of these genes. Previously, both of these MAP Kinases have been reported to phosphorylate and regulate the function of multiple transcription factors (Jalmi & Sinha, 2016; Zhou et al., 2020). Given that SOG1 functions as the master regulator of DNA repair genes, it is crucial to assess the interaction between MPK3/MPK6 and SOG1. In plants, *p53,* the master regulator of DNA damage response in animals, is absent; instead, *SOG1* has been identified as the functional homolog of *p53* (Yoshiyama, 2016). Both p53 and SOG1 are known to transcriptionally regulate an array of DNA repair genes and are also functionally regulated by ATM and ATR kinases when genome integrity is under threat (Ogita et al., 2018). Considering p53 is known to get phosphorylated by MAP kinase, the possibility that MPK3 and MPK6 phosphorylate SOG1 and regulate the expression of the DNA damage repair pathway becomes even more viable (Milnes et al., 1994). The protein-protein interaction study using Y2H and BiFC revealed that SOG1 do interact with MPK3 and MPK6. The *in vitro* kinase assay further confirmed that SOG1 gets phosphorylated by both MPK3 and MPK6. From the genetic analysis using sensitivity assays and root cell structure analysis, it also becomes evident that MPK3/6 and SOG1 function in a linear pathway in DNA-CL repair. The low sensitivity of *the mpk3-1 sog1-1* double mutant compared to *sog1-1*, at lower concentrations of MMC and CisP, could be due to hyperactivation of MPK6 in *mpk3-1,* as observed in western blot analysis in *mpk3-1*, and the primed condition of DNA repair genes even under control conditions. A similar trend of hyperaccumulation of MPK6 in *mpk3-1* and *vice versa* has been observed and reported previously in *mpk3* and *mpk6* null mutants. It is considered that MPK3 and MPK6 tend to maintain the dosage level in the absence of either protein under control conditions (Wang et al., 2008). Although MPK3 and MPK6 can maintain redundancy under control conditions, under stress conditions such as UV-B and chilling, *mpk3-1* and *mpk6-2* show mutant phenotypes (Besteiro et al., 2011; Li et al., 2017). Taken together, these observations suggest another line of SOG1 regulation, apart from previously reported ATR/ATM-mediated phosphorylation (Yoshiyama et al., 2013). It also indicates another regulatory conservation in the DNA damage repair pathway between animal and plant systems, as hypothesized. Whether the two phosphorylation-mediated pathways regulating SOG1 function operate in parallel to add stringency to the DNA repair pathway, or operate at different time points or in different layers of the same pathway, remains an open question.

DNA-CL repair, upon detection, is facilitated by protein complexes, including the FA core complex (composed of FANC proteins) and associated proteins. In plants, out of seven FANC proteins, only FANCM is found to be involved in DNA-CL repair, which indicates the possibility of an additional mechanism of the DNA-CL repair pathway in plants (Röhrig et al., 2018). Although not all core complex proteins are conserved in plants, associated proteins such as FAN1 have been identified in plants (Herrmann et al., 2015). In addition to FAN1, nuclease complexes such as MUS81-EME1 and XPF-ERCC1 have also been identified in plants. Other than these, RAD5A, a helicase, has been identified in *Arabidopsis* (Chen et al., 2008). Although these genes are functionally conserved in plants and other systems, with hints that plants may have additional regulatory mechanisms in DNA-CL repair, how these genes are transcriptionally regulated remains poorly understood. Comparative expression analysis in this study with the MAP Kinase and SOG1 mutants and the generated double mutants indicates that the MPK3/6-SOG1 axis is involved in regulating the expression of *FAN1 and RAD5A* genes. However, relative expression analysis of *HRQ1* and *MUS81* suggested another axis, independent of SOG1, that regulates the expression of DNA damage repair genes by MPK3 and MPK6. This suggests that MAP Kinases do not rely solely on SOG1 to regulate the expression of DNA-CL repair genes.

Previous studies have identified a cis-acting element (CTT[N7]AAG) required for SOG1 binding in a gene’s promoter. Later, it was identified that SOG1 regulates the expression of multiple DNA repair genes, such as *BRCA1* and *RAD51,* by binding to this cis-acting element (Ogita et al., 2018). We have also identified the cis-acting element in the promoter regions of *FAN1 and RAD5A.* As the upregulation of these two genes was comparatively low in sog1-1 compared to Col-0, this indicates that SOG1 probably binds to the identified motif and regulates their expression. Interestingly, a previous study has identified that both *RAD5A* and *FAN1* function together in the DNA-CL repair pathway (Herrmann et al., 2015). Considering the importance of these genes in DNA-CL repair, the physical binding of SOG1 in this promoter region of *RAD5A* was evaluated. *In silico* analysis, promoter luciferase assay and EMSA confirmed that SOG1 directly binds to the promoter of *RAD5A*. The genetic analysis using a sensitivity assay of root growth in *sog1-1*, *rad5a-2* mutants and the generated double mutant in the presence of MMC and CisP also indicated that *SOG1* and *RAD5A* function together in the DNA-CL repair pathway. The importance of *RAD5A* in CL repair has been previously studied and is also evident in this study. By placing *FAN1* and *RAD5A* under the control of MPK3/6-SOG1, this study provides an interesting insight into the DNA-CL repair pathway in plants.

Interestingly, in *the sog1-1* background, the expression patterns of *MPK3* and *MPK6* differed from those in Col-0: MPK3 expression was low, whereas *MPK6* expression was significantly higher under both MMC and CisP treatments. Interestingly, the protein levels of MPK6 and the phosphorylation levels of MAP Kinases were very high in the *sog1-1* seedling, even without genotoxic stress. Higher MPK6 protein levels and activation indicate lower MPK3 levels, as observed previously in this study. Later, three SOG1-binding sites were identified in the MPK3 promoter, and promoter luciferase assay and EMSA confirmed that SOG1 binds all three sites. SOG1 binding at the *MPK3* promoter and the reduced expression of *MPK3* in *sog1-1* upon exposure to MMC and CisP also suggest that SOG1 positively regulates MPK3 expression in a positive feedback loop. Feedback regulation of MPK3 expression has been observed previously, in which *SUB1*, an ERF family transcription factor, positively regulates MPK3 expression to control submergence tolerance in rice (Singh & Sinha, 2016).

Together, the findings of this study suggest that MPK3 and MPK6 are crucial positive regulators of DNA-CL damage repair. It is also evident that MPK3/6-mediated phosphorylation of SOG1 regulates the expression of crucial DNA-CL repair genes, such as *FAN1* and *RAD5A.* Together, the MPK3/6-SOG1-RAD5A axes function as crucial regulators of DNA-CL damage repair.

## Materials and methods

### Plant material and growth conditions

*Arabidopsis thaliana* ecotype Col-0 has been used for this study. All the mutants *mpk3-1 (SALK_151594)*, *mpk6-2 (SALK_073907)*, *sog1-1* and *rad5A-2 (SALK_047150)* have been previously described and are in the Col-0 background (Bhagat et al., 2022; Mannuss et al., 2010; Ogita et al., 2018; Verma et al., 2021). To generate double mutant lines, plants were grown under a 16 h light and 8 h dark photoperiod at 22 °C in a plant growth room.

### Treatment of the genotoxic component

For the sensitivity assay, post-vernalization seeds were placed on ½-strength MS medium with 1% sucrose and 0.8% agar with or without different concentrations of MMC or CisP. Seedlings were grown for 7 or 10 days post-germination, as specified for the respective experiment. For gene expression and protein content analysis, five-day-old seedlings grown on solid ½-strength MS media were transferred to liquid ½-strength MS media for 24 h. After that, MMC or CisP at a final concentration of 2.5 mg/l were added, and the seedlings were further incubated for different time points. After incubation, seedlings were harvested, immediately frozen in liquid Nitrogen, and stored at -80 °C until further processing.

### Root length analysis

Images of seedlings grown for 7 or 10 days post-germination as mentioned in respective experiment, were captured using a Canon 1300D DSLR camera. The root lengths of at least 50 seedlings from each condition were later recorded using ImageJ software.

### Confocal microscopy

To analyze the effect of MMC and CisP on root cell architecture, seeds were grown for five days post-germination on solid media as previously described, supplemented with or without 2.5mg/l MMC or CisP. After five days, a 1cm region of the root tip of the seedlings was collected and incubated with propidium iodide for five minutes, followed by three washes with water. After washing, root tips were observed under a Leica SP8 confocal microscope with a 20x ocular lens and 1x optical zoom.

### RNA isolation and gene expression analysis

RNA from seedlings were isolated using a plant RNA isolation kit (Qiagen) according to the manufacturer’s protocol. For cDNA preparation, 2 μg of total RNA was used, and cDNA was prepared using the RevertAid First Strand cDNA Synthesis Kit (Thermo Scientific) as per the manufacturer’s protocol. Gene expression levels were determined by quantitative real-time PCR. The 2^-ΔΔCt^ method was used to determine the relative abundance of genes in various conditions. *Actin10* and *EF2* were used as internal control genes. All the experiments were conducted with at least three biological replicates.

### Yeast-two-hybrid analysis

For Y2H analysis, the coding region of *SOG1* was cloned into the pGBKT7 vector, and *MPK3* and *MPK6* were cloned into the pGADT7 vector. Constructs were transformed into the yeast strain Y2H Gold and initially grown on SD-LW-supplemented media to select for double transformation. Colonies were later grown on SD-AHLW-supplemented media to detect interactions. Colonies growing steadily in quadruple dropout media are considered a positive interaction. 3-AT (3-amino-1,2,4-triazole) was added to quadruple dropout media as required to inhibit autoactivation.

### Bimolecular fluorescence complementation (BiFC) assay

For the BiFC assay, *MPK3* and *MPK6* were cloned in-frame with the C-terminus of the YFP protein and *SOG1* with the N-terminus of the YFP protein. Clones were transferred to the *EHA105 Agrobacterium* strain for infiltration in the *N. benthamiana* leaf. For co-infiltration, an appropriate combination of constructs in EHA105 was grown to an OD of 0.6 and then mixed with the p19 helper strain with an OD of 0.3. The YEB medium was replaced with 10 mM MES and 10 mM MgCl_2_, supplemented with 40 mg/l Acetosyringone. The culture was later infiltrated into the *N. benthamiana* leaf. YFP signal was visualized using a Leica SP8 confocal microscope within 36-48 h of infiltration.

### Recombinant protein isolation and *in vitro* kinase assay

For the isolation of recombinant proteins, SOG1, MPK3, MPK6, and MKK4^DD^ were in-frame cloned into the pGEX4t2 vector and transformed into the *E. coli* strain DE3 Rosetta. SOG1 protein was induced by adding 0.2mM IPTG at OD 0.6 and further incubated for 2 h at 28°C. For MPK3 and MPK6, 1 mM IPTG was used, and protein expression was induced at 18 °C overnight. Post-induction recombinant protein was isolated using glutathione Sepharose 4 B resin (G Biosciences).

An *in vitro* kinase assay was performed as described previously by Bhagatet al., (2022). Post-assay, the protein was separated using SDS-PAGE, and phosphorylation was detected using Typhoon biomolecular imagers.

### *In silico* promoter binding analysis

The three-dimensional structures for the SOG1 protein were predicted using the SwissModel server (https://swissmodel.expasy.org). From this de novo prediction, the best model was chosen, and the structure’s energy was minimized in the GalaxyRefine2 web server (https://galaxy.seoklab.org/cgi-bin/submit.cgi?type=REFINE2) to remove the clashes and refine the side chains. A canonical B-form double-stranded DNA structure representing the transcription factor binding site, along with 20 nucleotides upstream and downstream, was generated using the fiber module of 3DNA (v2.4.3). The molecular docking of SOG1 with the DNA structure was performed using the HDOCK server without imposing any binding constraints (http://hdock.phys.hust.edu.cn/). The top-ranked model was further visualized using PyMOL software (https://www.pymol.org/). Interface residues were identified based on a distance cutoff of ≤5.0 Å between protein and DNA atoms. Protein-DNA contacts, including residue-nucleotide pairs and interaction distances, were extracted from the docking output and further validated through PyMOL-based selection and iteration commands (e.g., iterate over contact residues).

### Promoter reporter assay

The coding region of SOG1 was cloned into the pGWB5 vector, and the promoter region of *RAD5A* (approximately 300bp from the translation start site) and *MPK3* (approximately 1.5kb from the translation start site) were cloned into the pGWB435 vector by the Gateway cloning method. The developed constructs, as well as empty vectors, were transformed into the *Agrobacterium* strain EHA105. An appropriate combination of the constructs was co-transformed into a single *N. benthamiana* leaf. Luciferase activity was detected after 48 h of infiltration. 1 mM luciferin was applied at the site of infiltration, and activity was recorded using the Chemi-doc imaging system (Bio-Rad). For the dual luciferase assay, the promoter region was cloned into the p635nRRF vector. Constructs in different combinations were transiently infiltrated into *N. benthamiana* leaves in different combinations. MMC and CisP (2.5 mg/L) were applied as required 36 h post-infiltration and incubated for 4 h. A dual-luciferase assay was conducted using the Dual-Luciferase Reporter Assay Kit (Promega), following the manufacturer’s protocol. Firefly luciferase (LUC) activity relative to *Renilla* luciferase (REN) activity was detected, and the relative LUC/REN ratio was calculated as described by Achary et al.(2025).

### Electrophoretic mobility shift assay (EMSA)

EMSA assay was performed as described by Chakraborty et al. (2024) with some modifications. The identified SOG1 binding site in the *RAD5A* and *MPK3* promoters were amplified from genomic DNA. The mutated promoter oligo with the desired changes was generated by base-extension overlap PCR using a mutation-specific primer pair. The PCR product was first dephosphorylated with CIP, and following purification, the DNA was labelled with [γ-32P]ATP using PNK. Radiolabeled DNAs were then incubated with different combinations in binding buffer (50mM Tris, pH 7.5; 350 mM KCl, 10 mM DTT, 2.5 mM EDTA, 10% glycerol) for 30 min. Post-binding, the protein-DNA cocktail was subjected to native PAGE (4% gel with a 79:1 acrylamide-bisacrylamide ratio). The mobility of labelled DNA was detected using Typhoon biomolecular imagers.

## Author contribution

GB and AKS planned the study and designed the experiments. GB conducted all the molecular biology experiments. GB, SJ and PS together conducted the root sensitivity assay, imaging, qRT-PCR and dual-luciferase experiments. GB and AKS analysed the data and wrote the manuscript. All authors have approved the final draft.

## Acknowledgment

Authors gratefully acknowledge Prof. Anne B. Britt for kindly sharing the *sog1-1* seeds. GB acknowledges the Department of Biotechnology, Government of India, for the fellowship. S.J. acknowledges the Anusandhan National Research Foundation, Department of Science and Technology, Government of India, for the fellowship. AKS thanks the Sir JC Bose Fellowship from the Anusandhan National Research Foundation, Department of Science and Technology, Government of India (File no.: JCB/2020/000041). The authors also acknowledge the Confocal Facility, DNA sequencing facility, Radioisotope facility and the Central Instrumentation Facility of NIPGR, New Delhi, India.

## Data Availability Statement

All data supporting the findings of this study are available within the paper and within its Supplementary file.

## Supplementary Figures

**Figure S1.**
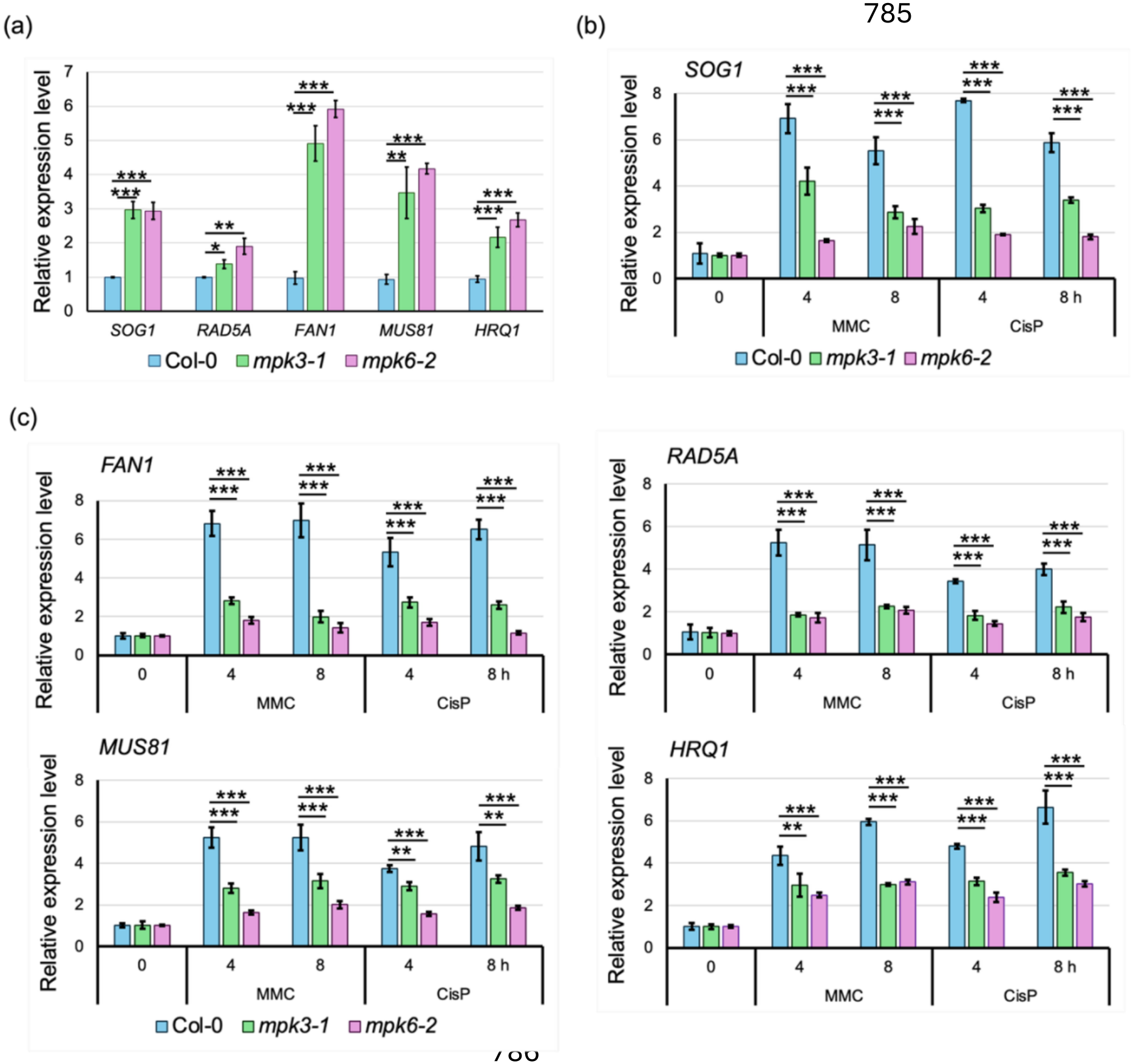
Comparative expression analysis of multiple DNA damage response genes in Col-0, *mpk3-1*, and *mpk6-2* backgrounds. **(a).** Expression levels of *SOG1* and DNA damage repair genes in the *mpk3-1* and *mpk6-2* backgrounds compared to Col-0 under control conditions. All the genes showed higher expression in *mpk3* and *mpk6* mutants even without any DNA-damage-causing additives. **(b).** Expression of *SOG1* in Col-0, *mpk3-1*, *mpk6-2* seedlings upon MMC and CisP treatment. A smaller relative increase in *SOG1* expression was observed in *mpk3* and *mpk6* mutants compared with Col-0 under the studied conditions. **(c).** Relative expression of *FAN1*, *RAD5A*, *MUS81* and *HRQ1* in Col-0, *mpk3-1* and *mpk6-2* background. Increase in relative expression of DNA damage repair genes were significantly lower in the mutant lines compared to Col-0, in presence of DNA-damage agents. P Value ≤ 0.001 ‘***’, ≤ 0.01 ‘**’, ≤ 0.05 ‘*’.

**Figure S2.**
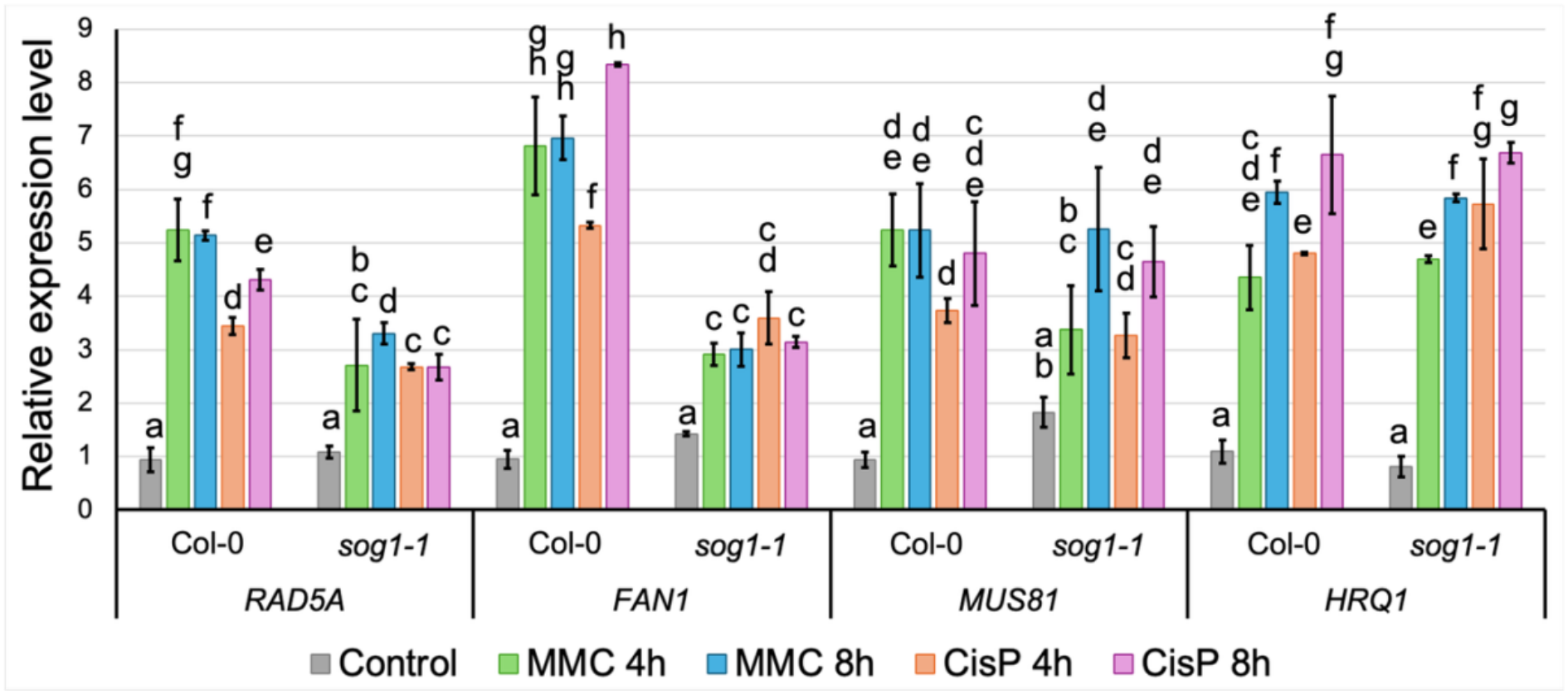
Comparative expression analysis of *FAN1*, *RAD5A*, *MUS81* and *HRQ1* in Col-0, *sog1-1* background. *FAN1* and *RAD5A* show low expression levels in the *sog1-1* background. *MUS81* showed similar expression in CisP treatment in both *sog1-1* and Col-0 backgrounds, but lower expression in *sog1-1* in early MMC treatment compared to Col-0. *HRQ1*, on the other hand, showed a moderately higher expression pattern in the *sog1-1* background compared to Col-0. Different letters represent significant changes observed in Tukey’s multiple comparisons test.

**Figure S3.**
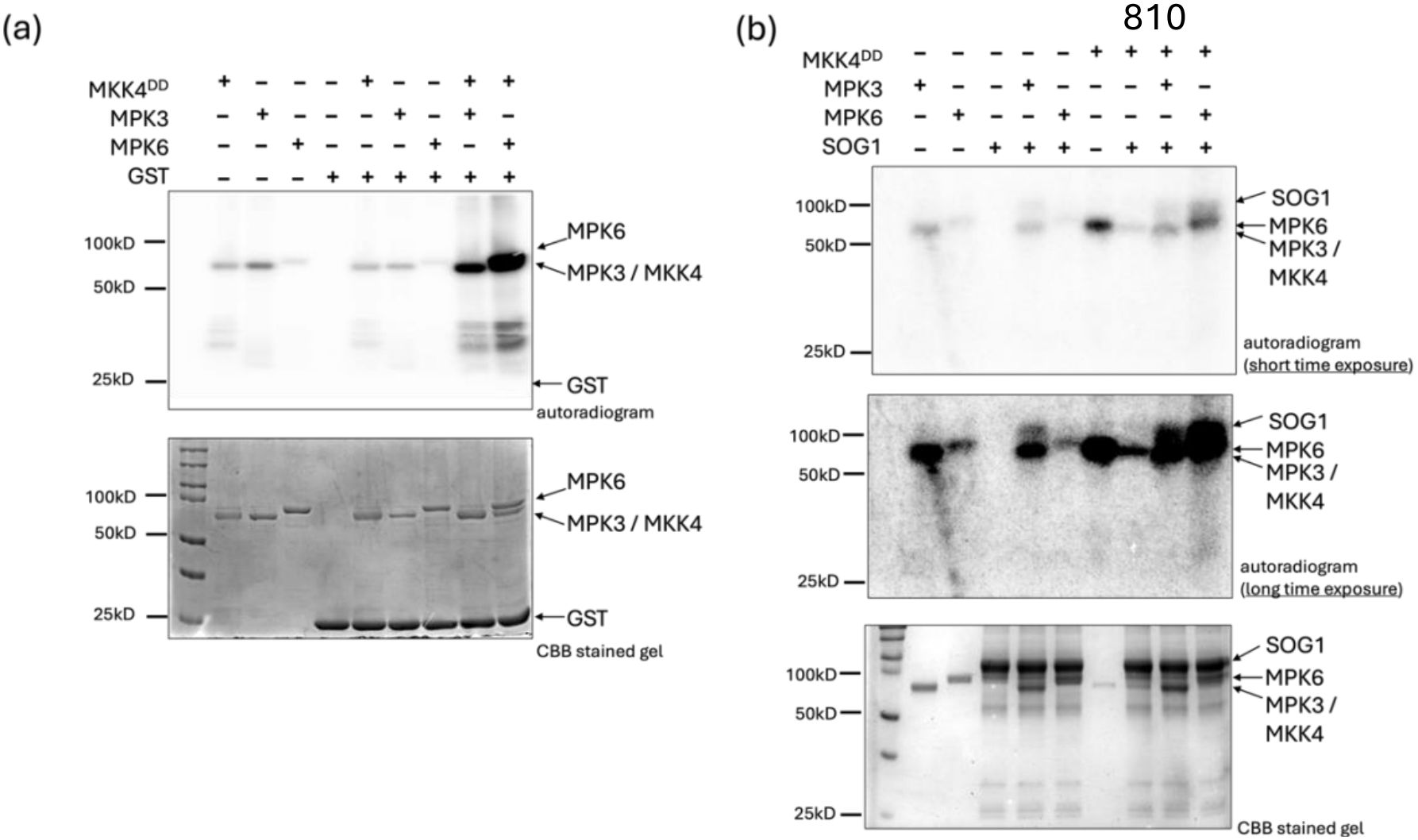
In vitro kinase assay of GST and SOG1 by MPK3, MPK6 and MKK4^DD^. **(a).** In vitro Kinase assay of GST shows no visible phosphorylation of GST when incubated with MKK4^DD^, MPK3, or MPK6 alone, or with activated MPK3 and MPK6. **(b).** SOG1 shows strong phosphorylation when incubated with activated MPK3 and MPK6, but no phosphorylation by MKK4^DD^. A moderate level of phosphorylation was observed when SOG1 was incubated with only MPK3.

**Figure S4.**
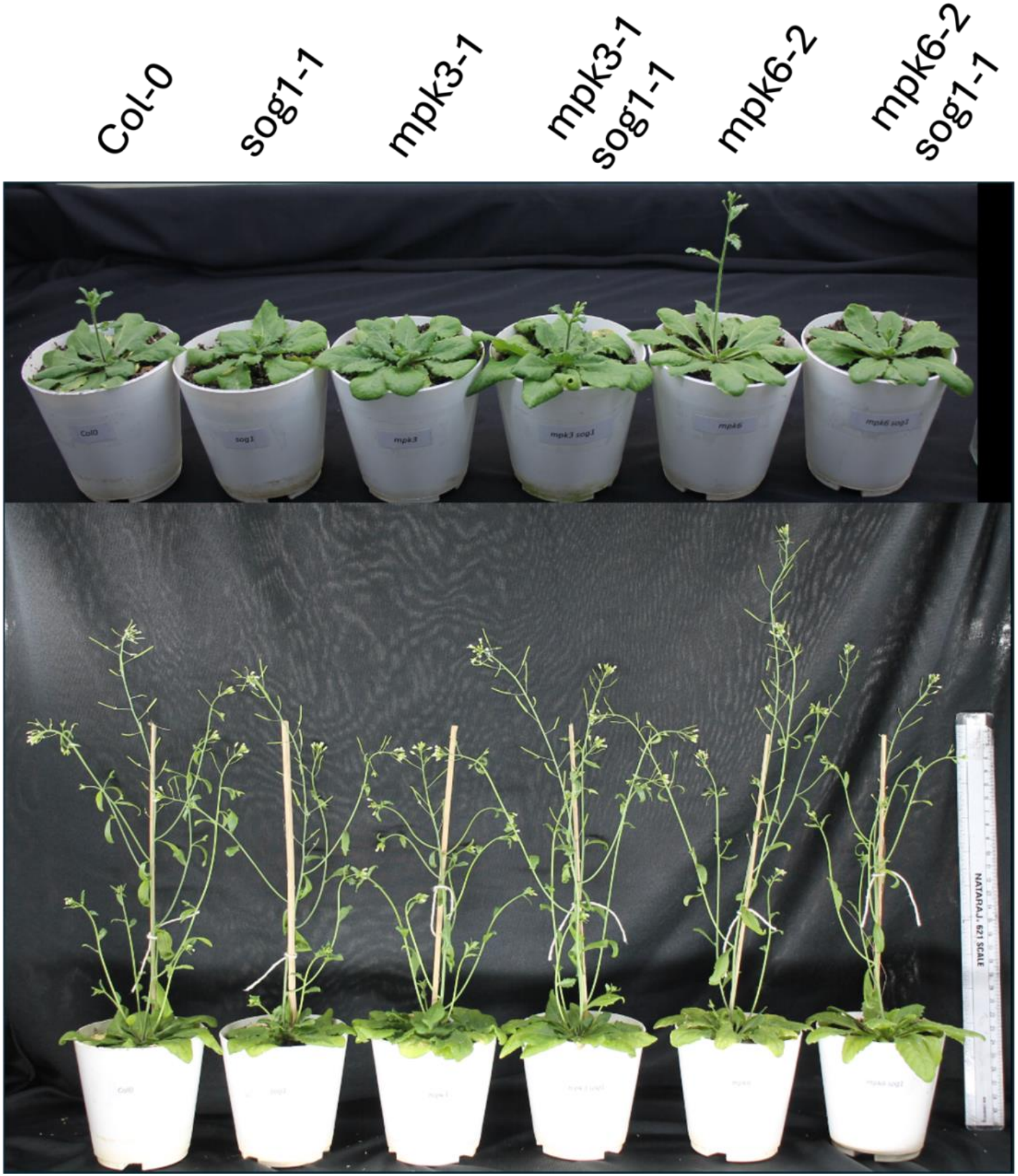
Image of Col-0, *sog1-1, mpk3-1, mpk3-1 sog1-1, mpk6-2* and *mpk6-2 sog1-1* in vegetative and reproductive stage. The mutant lines did not show any visible change in vegetative or reproductive growth parameters.

**Figure S5.**
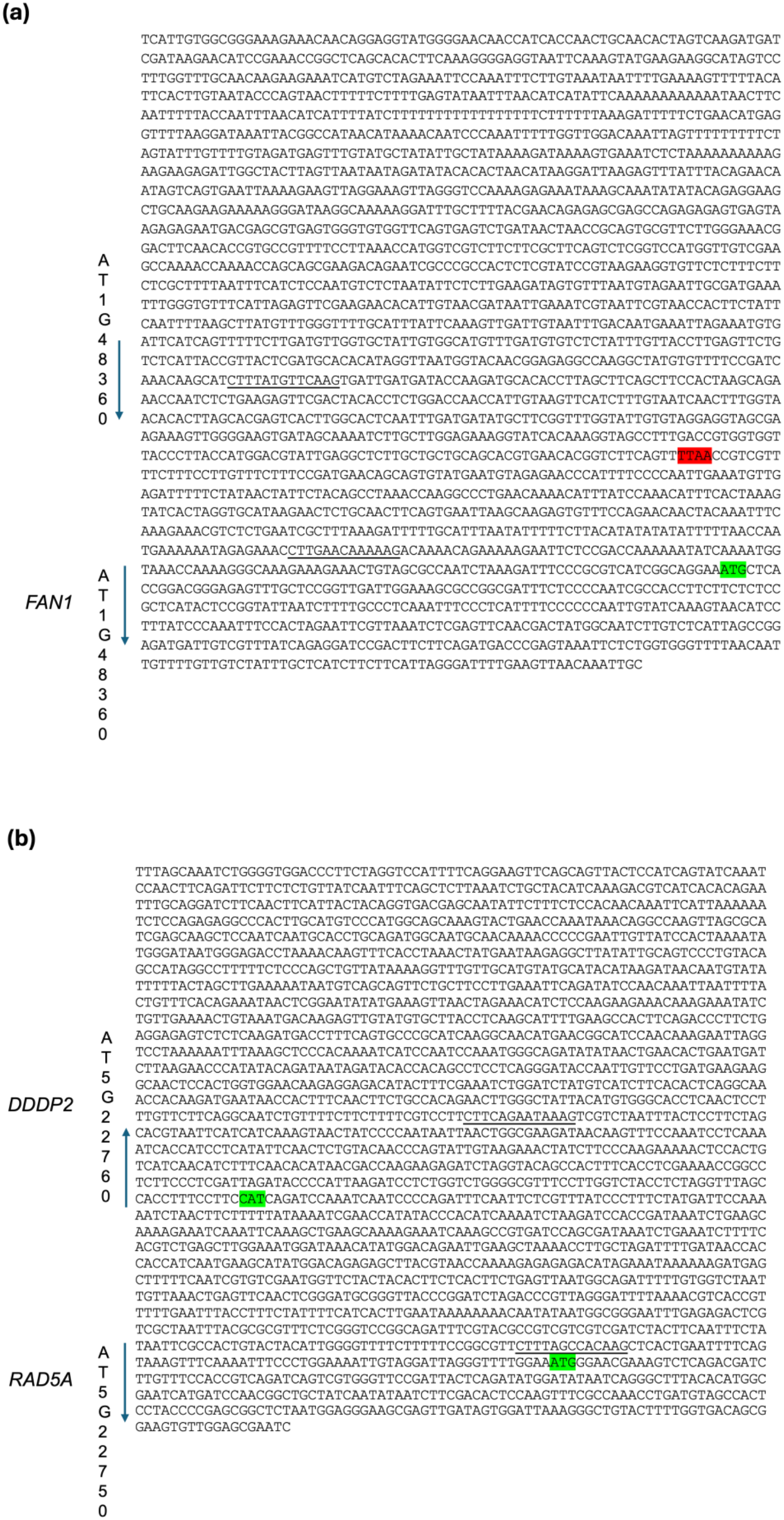
Promoter sequence of *FAN1* and *RAD5A*. **(a, b).** The promoter region of both *FAN1* (a) and *RAD5A* (b) contains the SOG1 binding sequence (underlined). The green highlight indicates the translation start site, and the red highlight indicates the stop site.

**Figure S6.**
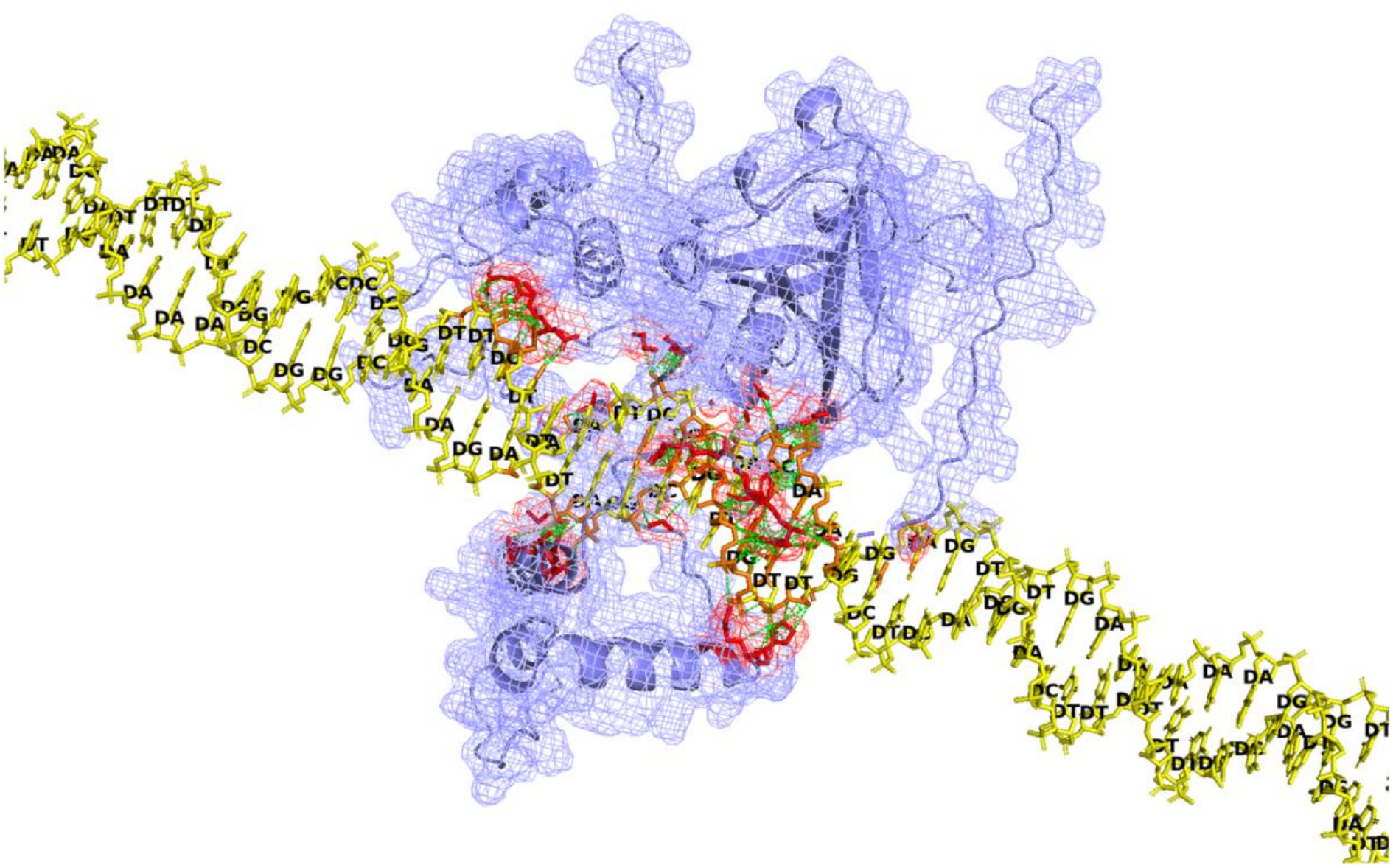
Structural model of protein-DNA interaction predicted by molecular docking. Molecular docking of the protein with double-stranded DNA was performed using HDOCK. The protein structure is shown as a blue mesh surface, while the DNA duplex is represented as sticks (yellow). Predicted interaction regions are highlighted, with key interface residues shown in stick representation (red/green).

**Figure S7.**
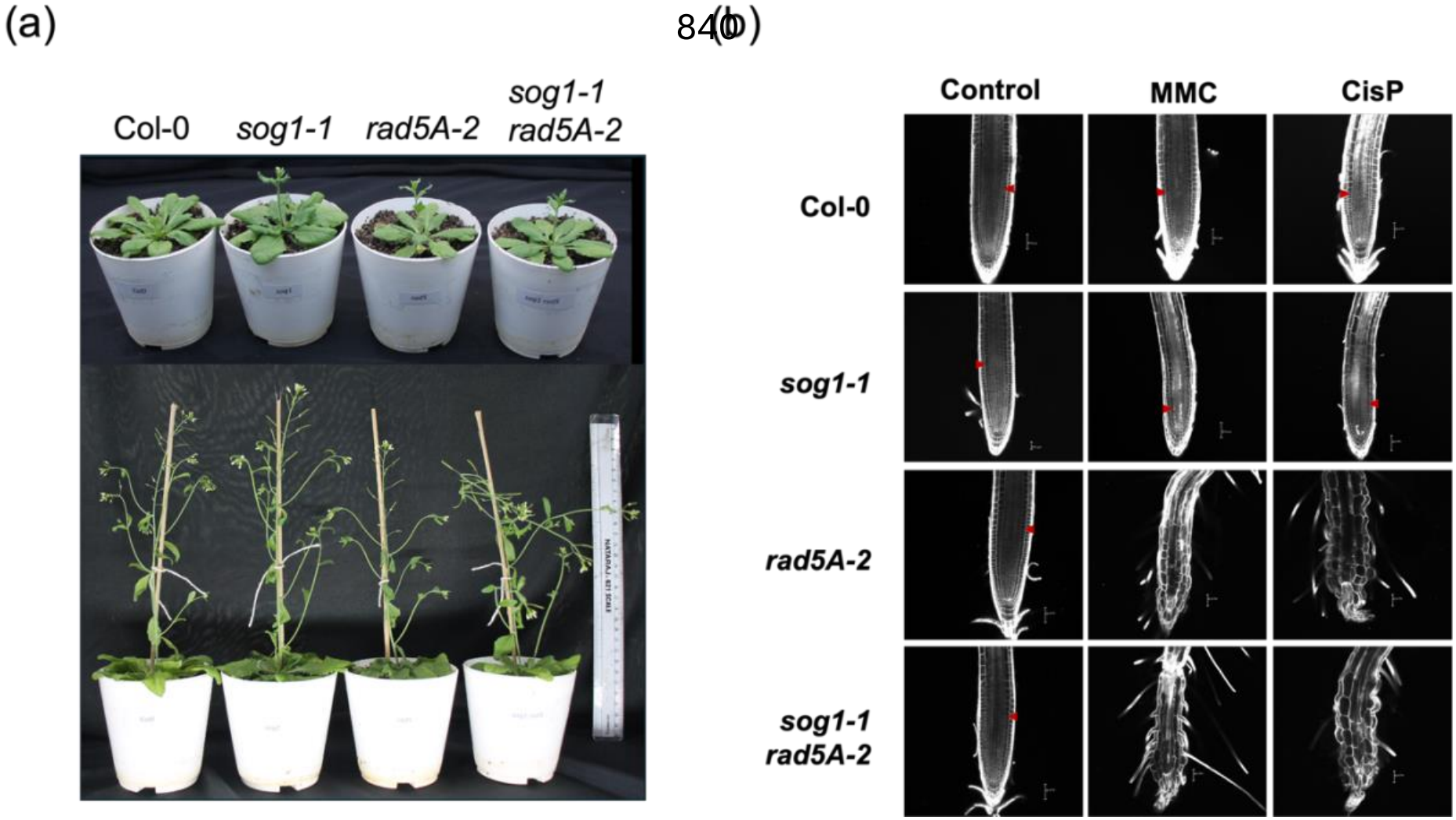
Image of Col-0, *sog1-1, rad5A-2* and *sog1-1 rad5A-2* in vegetative and reproductive stages, and their root morphology under normal and genotoxic stress condition. **(a).** Image depicting the studied lines at their vegetative and reproductive stage. The mutant lines did not show any visible change in vegetative or reproductive growth parameters. **(b).** Cellular phenotype of Col-0, *sog1-1, rad5A-2* and *sog1-1 rad5A-2* upon MMC and CisP treatment as observed under a confocal microscope. Roots were PI-stained for confocal microscopy.

**Figure S8.**
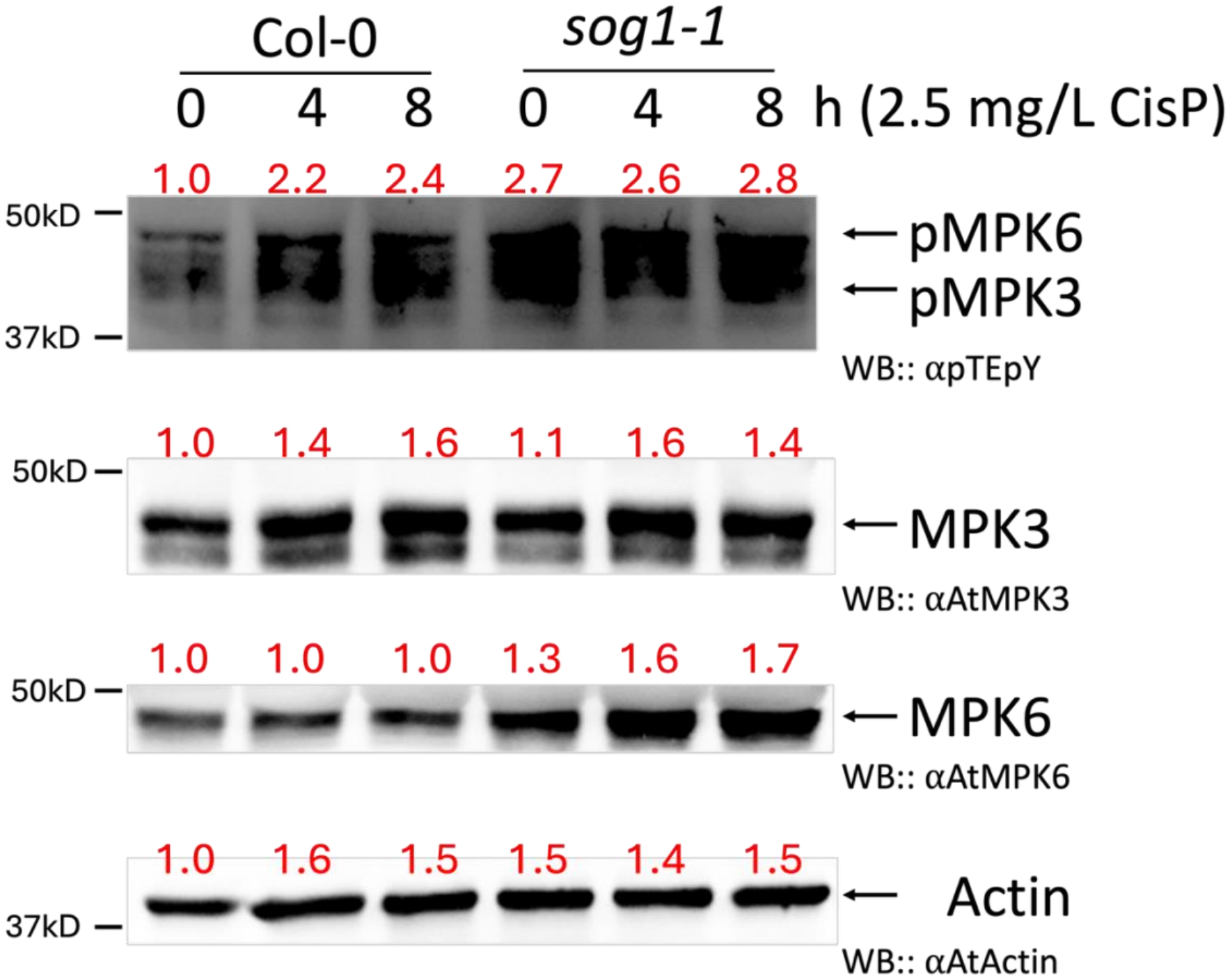
Detection of total and phosphorylated MAP Kinase protein levels in Col-0 and *sog1-1* backgrounds upon CisP treatment. Induction in active MAP Kinase and MPK6 protein level was observed in *sog1-1* background even under control condition. A significant increase in MPK6 total as well as active protein level was observed in *sog1-1* to that of col-0 under CisP treatment. Actin was used as a protein loading control.

**Figure S9.**
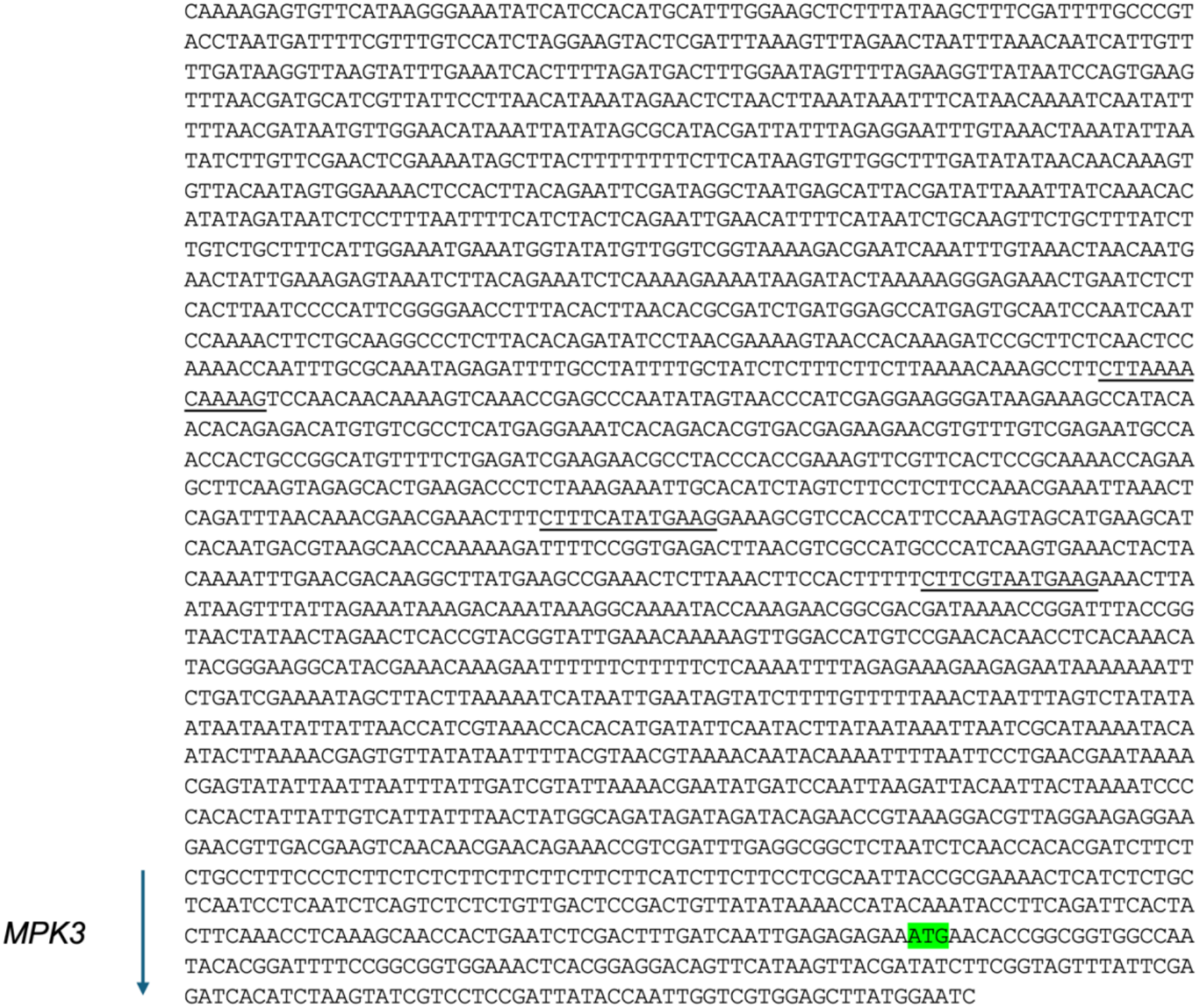
Promoter sequence of *MPK3* with SOG1 binding site. Three SOG1 binding sequences were detected in the *MPK3* promoter (underlined). The green highlight shows the translation start sequence.

## Bibliography

Achary, R. K., Kamble, N. U., Gautam, S., Hazra, A., Varshney, V., Mahawar, S., Laha, S., & Majee, M. (2025). The rice heat shock transcription factor OsHSFC1b increases seed weight, size, and vigor, but its function is disrupted by isoaspartyl modification. Plant Journal, 123(2). 10.1111/tpj.70365

Banerjee, G., Singh, D., Pandey, C., Jonwal, S., Basu, U., Parida, S. K., Pandey, A., & Sinha, A. K. (2023). Rice Mitogen-Activated Protein Kinase regulates serotonin accumulation and interacts with cell cycle regulators under prolonged UV-B exposure. Plant Physiology and Biochemistry, 203(October), 108078. 10.1016/j.plaphy.2023.108078

Banerjee, G., Singh, D., & Sinha, A. K. (2020). Plant cell cycle regulators: Mitogen-activated protein kinase, a new regulating switch? In Plant Science (Vol. 301). Elsevier Ireland Ltd. 10.1016/j.plantsci.2020.110660

Bao, W., Deng, Z., Zhuang, S., Xu, C., Yang, Z., Zheng, M., Zhang, R., Xu, M., Yan, S., & Wang, L. (2025). Post-translational modifications of SOG1 enable dynamic control of plant DNA damage response. In Sci. Adv (Vol. 11). https://www.science.org

Besteiro, M. A. G., Bartels, S., Albert, A., & Ulm, R. (2011). Arabidopsis MAP kinase phosphatase 1 and its target MAP kinases 3 and 6 antagonistically determine UV-B stress tolerance, independent of the UVR8 photoreceptor pathway. Plant Journal, 68(4), 727–737. 10.1111/j.1365-313X.2011.04725.x

Bhagat, P. K., Sharma, D., Verma, D., Singh, K., & Sinha, A. K. (2022). Arabidopsis MPK3 and MPK6 regulates D-glucose signaling and interacts with G-protein, RGS1. Plant Science, 325(September), 111484. 10.1016/j.plantsci.2022.111484

Bhatia, P., Mittal, L., Pandey, S., Khatoon, N. S., Sinha, A. K., & Gupta, M. (2026). Transcriptomics and OsWAK24–MPK3 crosstalk reveal resistance mechanism of primed rice seedlings against arsenic–iron. Journal of Experimental Botany, 77(10), 3133–3149. 10.1093/jxb/erag028

Brozovic, A., & Osmak, M. (2007). Activation of mitogen-activated protein kinases by cisplatin and their role in cisplatin-resistance. In Cancer Letters (Vol. 251, Number 1, pp. 1–16). Elsevier Ireland Ltd. 10.1016/j.canlet.2006.10.007

Chakraborty, A., Singh, B., Pandey, V., Parida, S. K., & Bhatia, S. (2024). MicroRNA164e suppresses NAC100 transcription factor-mediated synthesis of seed storage proteins in chickpea. New Phytologist, 242(6), 2652–2668. 10.1111/nph.19770

Chen, I. P., Mannuss, A., Orel, N., Heitzeberg, F., & Puchta, H. (2008). A homolog of ScRAD5 is involved in DNA repair and homologous recombination in Arabidopsis. Plant Physiology, 146(4), 1786–1796. 10.1104/pp.108.116806

Enderle, J., Dorn, A., Beying, N., Trapp, O., & Puchta, H. (2019). The protease WSS1A, the endonuclease MUS81, and the phosphodiesterase TDP1 are involved in independent pathways of DNA-protein crosslink repair in plants. Plant Cell, 31(4), 775–790. 10.1105/tpc.18.00824

Enderle, J., Dorn, A., & Puchta, H. (2019). DNA- and DNA-protein-crosslink repair in plants. In International Journal of Molecular Sciences (Vol. 20, Number 17). MDPI AG. 10.3390/ijms20174304

Herrmann, N. J., Knoll, A., & Puchta, H. (2015). The nuclease FAN1 is involved in DNA crosslink repair in Arabidopsis thaliana independently of the nuclease MUS81. Nucleic Acids Research, 43(7), 3653–3666. 10.1093/nar/gkv208

Hu, Z., Cools, T., Kalhorzadeh, P., Heyman, J., & Veylder, L. De. (2015). Deficiency of the Arabidopsis helicase RTEL1 triggers a SOG1-dependent replication checkpoint in response to DNA cross-links. Plant Cell, 27(1), 149–161. 10.1105/tpc.114.134312

Ichimura, K., Mizoguchi, T., Yoshida, R., Yuasa, T., & Shinozaki, K. (2000). Various abiotic stresses rapidly activate Arabidopsis MAP kinases ATMPK4 and ATMPK6. Plant Journal, 24(5), 655–665. 10.1046/j.1365-313X.2000.00913.x

Jalmi, S. K., & Sinha, A. K. (2015). ROS mediated MAPK signaling in abiotic and biotic stress-striking similarities and differences. In Frontiers in Plant Science (Vol. 6, Number September). Frontiers Research Foundation. 10.3389/fpls.2015.00769

Jalmi, S. K., & Sinha, A. K. (2016). Functional Involvement of a Mitogen Activated Protein Kinase Module, OsMKK3-OsMPK7-OsWRK30 in Mediating Resistance against Xanthomonas oryzae in Rice. Scientific Reports, 6. 10.1038/srep37974

Jammes, F., Song, C., Shin, D., Munemasa, S., Takeda, K., Gu, D., Cho, D., Lee, S., Giordo, R., Sritubtim, S., Leonhardt, N., Ellis, B. E., Murata, Y., & Kwak, J. M. (2009). MAP kinases MPK9 and MPK12 are preferentially expressed in guard cells and positively regulate ROS-mediated ABA signaling. 10.1073/pnas.0907205106

Kobbe, D., Kahles, A., Walter, M., Klemm, T., Mannuss, A., Knoll, A., Focke, M., & Puchta, H. (2016). AtRAD5A is a DNA translocase harboring a HIRAN domain which confers binding to branched DNA structures and is required for DNA repair in vivo. Plant Journal, 88(4), 521–530. 10.1111/tpj.13283

Li, H., Ding, Y., Shi, Y., Zhang, X., Zhang, S., Gong, Z., & Yang, S. (2017). MPK3- and MPK6-Mediated ICE1 Phosphorylation Negatively Regulates ICE1 Stability and Freezing Tolerance in Arabidopsis. Developmental Cell, 43(5), 630–642.e4. 10.1016/j.devcel.2017.09.025

Manna, M., Rengasamy, B., & Sinha, A. K. (2023). Revisiting the role of MAPK signalling pathway in plants and its manipulation for crop improvement. In Plant Cell and Environment (Vol. 46, Number 8, pp. 2277–2295). John Wiley and Sons Inc. 10.1111/pce.14606

Mannuss, A., Dukowic-Schulze, S., Suer, S., Hartung, F., Pacher, M., & Puchta, H. (2010). RAD5A, RECQ4A, AND MUS81 have specific functions in homologous recombination and define different pathways of dna repair in Arabidopsis thaliana. Plant Cell, 22(10), 3318–3330. 10.1105/tpc.110.078568

Milnes, D. M., Campbell, D. G., Caudwell, F. B., & Meekso, D. W. (1994). THE JOURNAL OF BIOLWICAL CHEMISTRY Phosphorylation of the Tumor Suppressor Protein p53 by Mitogen-activated Protein Kinases" 5 Recipient of a Medical Research Council Senior Nonclinical Fellow-ship (Vol. 269, Number 12). 10.1016/S0021-9258(17)37101-6

Ogita, N., Okushima, Y., Tokizawa, M., Yamamoto, Y. Y., Tanaka, M., Seki, M., Makita, Y., Matsui, M., Okamoto-Yoshiyama, K., Sakamoto, T., Kurata, T., Hiruma, K., Saijo, Y., Takahashi, N., & Umeda, M. (2018). Identifying the target genes of SUPPRESSOR OF GAMMA RESPONSE 1, a master transcription factor controlling DNA damage response in Arabidopsis. Plant Journal, 94(3), 439–453. 10.1111/tpj.13866

Röhrig, S., Dorn, A., Enderle, J., Schindele, A., Herrmann, N. J., Knoll, A., & Puchta, H. (2018). The RecQ-like helicase HRQ1 is involved in DNA crosslink repair in Arabidopsis in a common pathway with the Fanconi anemia-associated nuclease FAN1 and the postreplicative repair ATPase RAD5A. New Phytologist, 218(4), 1478–1490. 10.1111/nph.15109

Sakamoto, A. N., Yokota, Y., Perroud, P. F., Oshima, Y., Nogué, F., & Hase, Y. (2025). The model moss Physcomitrium patens relies heavily on homologous recombination to repair DNA double-strand breaks. DNA Repair, 152. 10.1016/j.dnarep.2025.103881

Shao, Y., Yu, X., Xu, X., Li, Y., Yuan, W., Xu, Y., Mao, C., Zhang, S., & Xu, J. (2020). The YDA-MKK4/MKK5-MPK3/MPK6 Cascade Functions Downstream of the RGF1-RGI Ligand–Receptor Pair in Regulating Mitotic Activity in Root Apical Meristem. Molecular Plant, 13(11), 1608–1623. 10.1016/j.molp.2020.09.004

Shi, Y., Zhang, Z., Yan, Z., Chu, H., & Luo, C. (2025). Tomato mitogen-activated protein kinase: mechanisms of adaptation in response to biotic and abiotic stresses. In Frontiers in Plant Science (Vol. 16). Frontiers Media SA. 10.3389/fpls.2025.1533248

Singh, D., Banerjee, G., Verma, N., & Sinha, A. K. (2023). MAP kinases may mediate regulation of the cell cycle in rice by E2F2 phosphorylation. FEBS Letters, 597(23), 2993–3009. 10.1002/1873-3468.14753

Singh, P., & Sinha, A. K. (2016). A positive feedback loop governed by SUB1A1 interaction with MITOGEN-ACTIVATED PROTEIN KINASE3 imparts submergence tolerance in rice. Plant Cell, 28(5), 1127–1143. 10.1105/tpc.15.01001

Sjogren, C. A., & Larsen, P. B. (2015). Aluminum-Dependent Root Growth Inhibition as Mediated by DNA-Damage Responses (pp. 47–62). 10.1007/978-3-319-19968-9_3

Verma, D., Bhagat, P. K., & Sinha, A. K. (2021). A dual-specificity phosphatase, MAP kinase phosphatase 1, positively regulates blue light-mediated seedling development in Arabidopsis. Planta, 253(6), 1–13. 10.1007/s00425-021-03649-6

Wang, H., Liu, Y., Bruffett, K., Lee, J., Hause, G., Walker, J. C., & Zhang, S. (2008). Haplo-insufficiency of MPK3 in MPK6 mutant background uncovers a novel function of these two MAPKs in Arabidopsis ovule development. Plant Cell, 20(3), 602–613. 10.1105/tpc.108.058032

Yeh, C. M., Chien, P. S., & Huang, H. J. (2007). Distinct signalling pathways for induction of MAP kinase activities by cadmium and copper in rice roots. Journal of Experimental Botany, 58(3), 659–671. 10.1093/jxb/erl240

Yeh, C. M., Hsiao, L. J., & Huang, H. J. (2004). Cadmium Activates a Mitogen-Activated Protein Kinase Gene and MBP Kinases in Rice. In Plant Cell Physiol (Vol. 45, Number 9). https://academic.oup.com/pcp/article/45/9/1306/1857644

Yoshiyama, K. O. (2016). SOG1: A master regulator of the DNA damage responsein plants. Genes and Genetic Systems, 90(4), 209–216. 10.1266/ggs.15-00011

Yoshiyama, K. O., Kaminoyama, K., Sakamoto, T., & Kimura, S. (2017). Increased phosphorylation of ser-gln sites on SUPPRESSOR OF GAMMA RESPONSE1 strengthens the DNA damage response in Arabidopsis thaliana. Plant Cell, 29(12), 3255–3268. 10.1105/tpc.17.00267

Yoshiyama, K. O., Kobayashi, J., Ogita, N., Ueda, M., Kimura, S., Maki, H., & Umeda, M. (2013). ATM-mediated phosphorylation of SOG1 is essential for the DNA damage response in Arabidopsis. EMBO Reports, 14(9), 817–822. 10.1038/embor.2013.112

Zhou, J., Wang, X., He, Y., Sang, T., Wang, P., Dai, S., Zhang, S., & Meng, X. (2020). Differential phosphorylation of the transcription factor WRKY33 by the protein kinases CPK5/CPK6 and MPK3/MPK6 cooperatively regulates camalexin biosynthesis in arabidopsis. Plant Cell, 32(8), 2621–2638. 10.1105/tpc.19.00971

